# Transient intermediates generate bistability and oscillations in a kinetic model of H190A ovine prion oligomer depolymerization

**DOI:** 10.64898/2026.12.04.770738

**Authors:** Theo Loureaux, Paul Lemarre, Human Rezaei, Laurent Pujo-Menjouet, Suzanne Sindi

## Abstract

Prion proteins assemble into oligomers whose fragmentation kinetics remain poorly understood. Static light scattering (SLS) of depolymerizing P1 oligomers of the H190A ovine prion protein shows a rapid initial drop in weight-average molecular weight. The second phase of the experiment depends on the concentration: at high concentrations the signal falls below its final level and then recovers (an undershoot), whereas at low concentrations it climbs back above its final level before settling (an overshoot). Classical growth–fragmentation models cannot produce this switch. We propose a mass-conserving kinetic model in which oligomers grow on 12-mer bases, and a transient dimer and a transient 6-mer mediate assembly and catalyze the fragmentation of bases. We establish the well-posedness of the model, approximate its equilibria analytically, and show numerically that it is bistable over a range of concentrations and undergoes a supercritical Hopf bifurcation at higher concentrations. Removing components one at a time shows that the high-concentration undershoot requires 6-mer-catalyzed fragmentation, and that bistability arises solely from autocatalytic formation of bases. Compared with the SLS data, the model reproduces the initial drop and produces an undershoot at high concentrations, but not the overshoot at low concentrations. In the data, both transients reach their first minimum 12–25 minutes after heating at every concentration, which suggests a slow, first-order process missing from the model. Bistability present in our model yields a testable prediction: isolated P1 and pure monomers at the same concentration should relax to different states.

**SIGNIFICANCE:** Prion diseases are driven by misfolded protein assemblies, but the reactions that build and break these assemblies remain poorly understood. Light-scattering experiments on oligomers of a prion protein mutant reveal depolymerization dynamics that standard models do not explain. We build and analyze a minimal kinetic model involving short-lived intermediate species. The model accounts for part of the observed behavior, including the initial loss of size and the dynamics at high concentration. It also predicts bistability: at the same protein concentration, the system settles into different states depending on whether aggregates are present initially, which can be tested directly. Its failure at low concentrations suggests that the scheme lacks a slow process, which narrows the search for the underlying mechanism.

## INTRODUCTION

Prion proteins (PrP) are cell-surface glycoproteins expressed in many mammalian tissues, with particularly high abundance in the central nervous system. In their native conformation (PrP^*C*^), they are monomeric, *α*-helical, and non-pathogenic. However, PrP has the unusual ability to misfold into a *β*-sheet, aggregation-prone state (PrP^*Sc*^), which can template its conformation onto native molecules (1, 2). This self-propagating misfolding process underlies several fatal neurodegenerative diseases, including scrapie in sheep, bovine spongiform encephalopathy, and Creutzfeldt–Jakob disease in humans (1). A central feature of prion biology is the formation of oligomeric and fibrillar assemblies that act as intermediates in the conversion process (3, 4). These assemblies exhibit remarkable structural diversity, often referred to as strain diversity, and their size distribution, stability, and interconversion dynamics are believed to play key roles in infectivity and disease progression (3, 5–7). Because in vivo prion replication is difficult to monitor directly, *in vitro* systems based on recombinant PrP, such as ovine PrP (OvPrP), provide a controlled setting to study the early steps of aggregation, fragmentation, and conformational change (8, 9).

Prion proteins from ovine species (OvPrP) spontaneously assemble into a heterogeneous set of oligomeric structures under elevated temperatures (≥ 50°C) and sufficiently high monomer concentrations (> 3*µ*M) (9, 10). Early studies using size-exclusion chromatography (SEC) demonstrated that OvPrP monomers rapidly form multiple oligomeric subpopulations when incubated under such conditions (9, 10). SEC separates macromolecules according to their hydrodynamic size as they traverse a porous gel matrix; when coupled to UV absorbance detection, it provides a quantitative readout of the distribution of protein mass across elution volumes, and thus across oligomer sizes. A typical chromatogram is shown in Fig. 1 and reveals two major oligomeric subpopulations in addition to the monomer peak.

**Figure 1:**
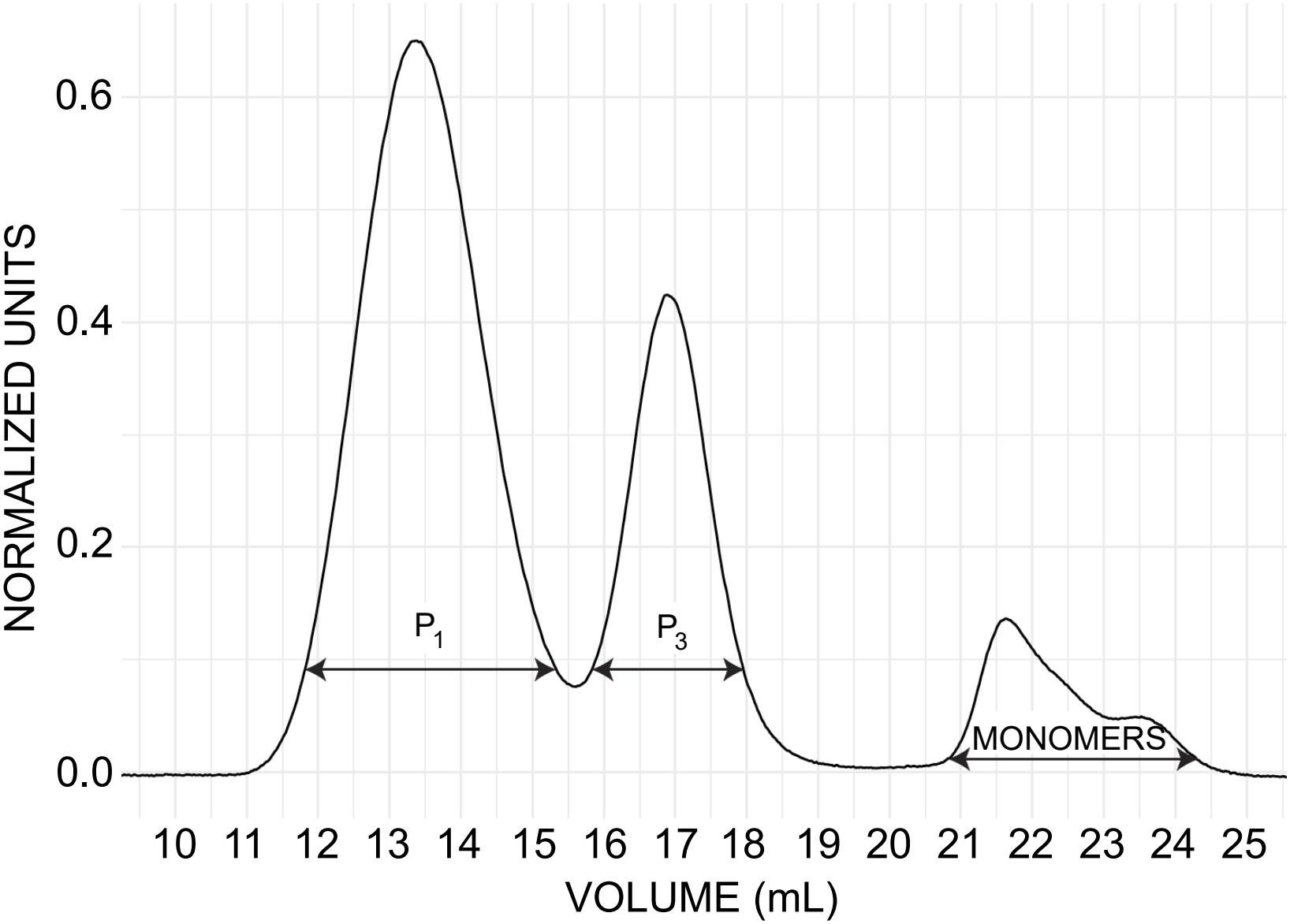
Size-exclusion chromatography of OvPrP oligomers. Normalized absorbance at 280 nm vs elution volume, in the case of wild-type OvPrP oligomers formed by incubation of monomers at 100 *µ*M and 48°C for 90 minutes (H.R., unpublished data, 2021); comparable profiles were reported in (10, 11).

Although earlier work proposed the presence of three underlying distributions (10), the data are more parsimoniously interpreted as two dominant species, which we denote P1 and P3 (12). P3 corresponds to small oligomers centered around 9-mers, whereas P1 comprises larger assemblies ranging from 20-mers to 60-mers. Importantly, only P1 oligomers act as precursors to infectious prion fibrils: upon ultracentrifugation, P1 condenses into aggregates capable of templated misfolding, whereas P3 does not. The formation and evolution of these subpopulations depend strongly on incubation conditions. Both P1 and P3 appear within minutes, but P1 grows and shifts toward larger sizes on a much slower timescale. Interestingly, at lower monomer concentrations, P1 tends to reach larger final sizes than at higher concentrations (10), suggesting that the kinetics of assembly and the availability of monomeric substrate jointly shape the oligomer size distribution.

Genetic manipulations further highlight the complexity of OvPrP oligomerization. Several point mutations alter the balance between P1 and P3, with some variants favoring one subpopulation, and others failing to self-oligomerize altogether. A notable example is the H190A mutant, which accumulates almost exclusively in the P1 region of SEC chromatograms, as shown in Fig. S1 and Fig. 2. Because P1 is the only subpopulation capable of giving rise to infectious prions, H190A has been the focus of multiple biochemical and biophysical investigations.

**Figure 2:**
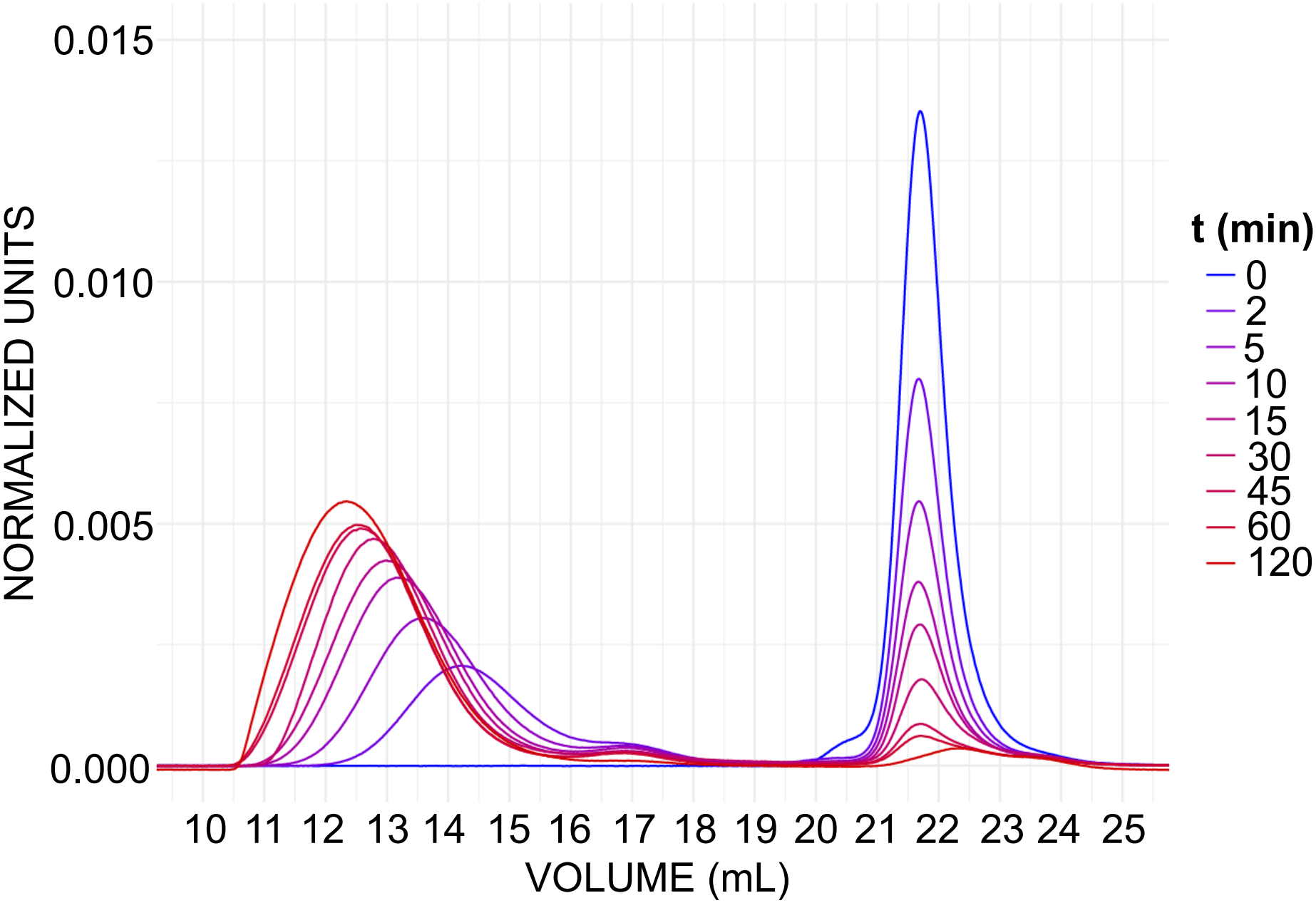
Dynamics of formation of H190A OvPrP oligomers. Size-exclusion chromatograms taken at various times (indicated by color) during incubation at 48°C and for an initial concentration of 80 *µ*M of H190A OvPrP (H.R., unpublished data, 2021). See also (13).

Co-polymerization experiments provide additional insight into the interactions between different PrP variants. Non-self-polymerizing mutants can be efficiently incorporated into P1 oligomers formed by wild-type or H190A PrP. Even more strikingly, mixtures of subcritical concentrations of wild-type PrP (which do not oligomerize on their own) with non-self-polymerizing mutants produce a full oligomer distribution, despite neither component being able to form oligomers in isolation. These observations suggest the existence of an early conformational transition that precedes detectable oligomer accumulation, one that is invisible to SEC but nonetheless essential for subsequent assembly. Although the precise nature of this conformational change remains unresolved, it appears to enable oligomerization in mutants that otherwise remain monomeric. Our modeling framework incorporates this property explicitly.

While SEC treats P1 as a single broad peak, higher-resolution imaging reveals that it contains multiple structural species. Atomic Force Microscopy (AFM), which probes deposited molecules at nanometer resolution using a scanning tip (14, 15), shows, as in Fig. 3 that P1 oligomers consist of at least two distinct morphological elements: large spherical particles (*S* elements) and straight, rod-like extensions (*E* elements). AFM images are acquired after isolating P1 oligomers from the reaction mixture, ensuring that monomers are absent and that the observed structures correspond to stable assemblies. OvPrP oligomers are immobile at room temperature, allowing AFM to capture their morphology without perturbing their organization. Although the functional relationship between *S* and *E* elements remains to be clarified, one hypothesis is that *S* structures serve as nucleating platforms for the growth of *E* extensions.

**Figure 3:**
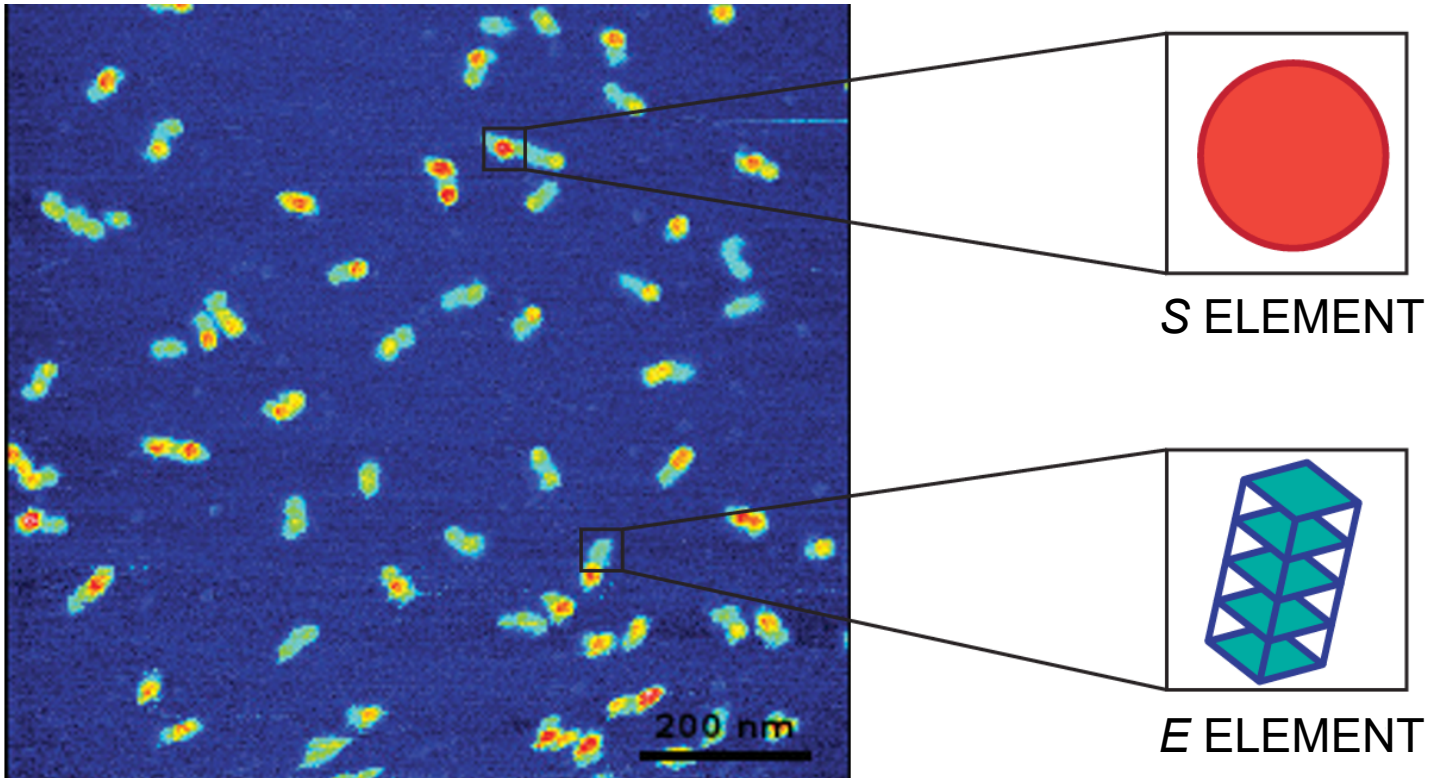
Typical AFM image of wild-type P1 oligomers. (Left) AFM image (H.R., unpublished data, 2026); the color codes for the height of the objects, from 0 (blue) to 8 nm (red). (Right) Schematic representation of the different types of elements identified in the P1 subpopulation. A comparable two-domain architecture of wild-type oligomers is described in (16).

To probe the stability and interconversion of these oligomeric species, depolymerization experiments are performed by subjecting isolated oligomers to thermal destabilization (10, 12). These assays are typically monitored using Static Light Scattering (SLS), a non-invasive technique based on Rayleigh scattering (17, 18). A laser beam illuminates the sample, and the intensity of scattered light, which is proportional to the weight-average molecular weight *M*_*w*_, is recorded over time. For a size distribution *C*_*i*_ (*t*), where *C*_*i*_ denotes the concentration of assemblies of size *i*, the *M*_*w*_ is the ratio of the second-order moment of the system by its first-order moment, or mass:

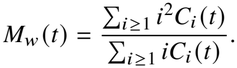

In a closed system, the denominator is constant, so the SLS signal directly tracks the second-order moment ∑ _*i*≥1_ *i*^2^*C*_*i*_ (*t*), providing a real-time, nonlinear measure of aggregate size evolution on a timescale of seconds, far faster than what SEC or AFM can achieve. Depolymerization of isolated wild-type P1 oligomers reveals a striking phenomenon. Above a threshold concentration (~ 7*µ*M), thermal destabilization at 50°C is followed not by a simple return to monomers, but by the slow emergence of even larger assemblies. SEC chromatograms collected at various time points show no detectable intermediates between P1 and monomers during either depolymerization or re-polymerization. Instead, the system appears to undergo a direct transfer of mass between two underlying subpopulations, producing assemblies larger than those initially present. A simple one-way transition model was proposed to explain these observations and was shown to reproduce the experimental data with good agreement (12).

As shown in Fig. 2, H190A was identified as a mutant that favors the formation of mostly P1 (13). AFM shows H190A P1 oligomers to be similar to wild-type P1, but their depolymerization reveals complex, unexplained behavior. In these experiments, H190A OvPrP was incubated at 50 *µ*M and 48 °C for 90 min, P1 was isolated by size-exclusion chromatography, diluted to the desired monomer-equivalent concentration, and incubated at 50 °C (see Materials and Methods). Fig. 4 shows the SLS signal during depolymerization at various concentrations. Since all samples start from the same initial composition of objects, differing only in dilution, the SLS curves overlap at the beginning.

**Figure 4:**
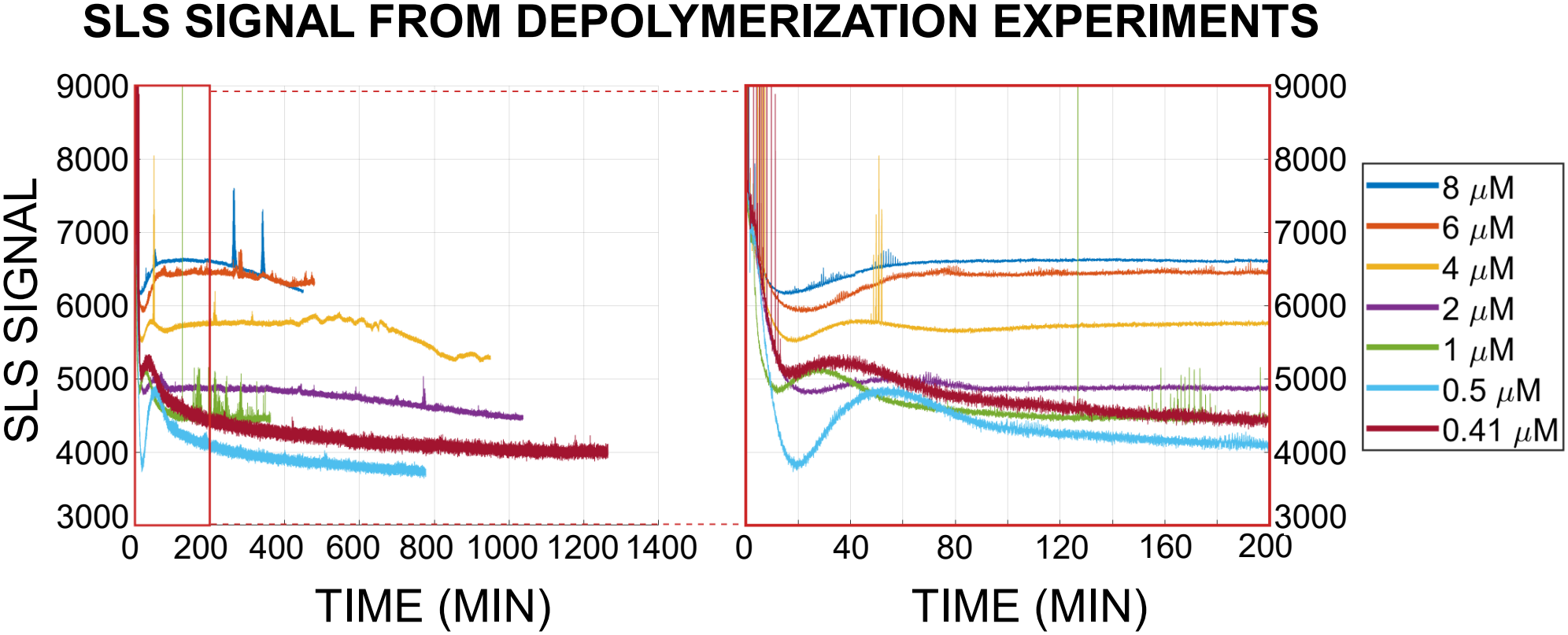
Evolution of the SLS signal during depolymerization experiments for several initial concentrations of monomer-equivalent aggregates *C*_0_. Time is in mins. After an initial drop, the signal rises above its long-term level at low *C*_0_ and falls below it at high *C*_0_.

Two features stand out. First, the signal drops rapidly during the first minutes at every concentration, which suggests a first-order process. Second, the transient that follows depends on concentration. At low concentrations (0.41–1 *µ*M) the signal reaches a first minimum 12 to 25 min after heating and then rises 650 to 750 units above its long-term level. At high concentrations (4–8 *µ*M) it falls 220 to 520 units below that level, with a crossover around 2 *µ*M. The long-term level itself does not decrease monotonically with *C*_0_ below 1 *µ*M. Finally, the signal shows brief, isolated spikes.

Classical Becker-Döring models cannot account for these features: with reversible monomer addition and mass-action kinetics, any finite truncation satisfies detailed balance, so that for each total mass the system has a unique, globally attracting equilibrium at which the linearization has only real eigenvalues (19). Such models therefore exclude bistability and oscillations, and the concentration enters only through polymerization, which dominates as *C*_0_ increases. Non-classical depolymerization kinetics of PrP have motivated modified aggregation models before: a model with two monomeric species and monomer-induced depolymerization was proposed to explain oscillations observed in PrP depolymerization experiments (20, 21). Because every reaction in (20, 21) is bimolecular, diluting the same sample by a factor *s* > 0 only rescales time: the weight-average molecular weight at concentration *sC*_0_ follows the same curve as at *C*_0_, but *s* times faster. In its published form, this model therefore cannot produce the concentration-dependent switch from overshoot to undershoot in Fig. 4, nor long-term levels that vary with concentration.

## MATERIALS AND METHODS

### Experimental Materials

#### Preparation and isolation of H190A PrP oligomers

Oligomerization of the H190A PrP mutant was induced following the protocol described in (13). Briefly, the H190A PrP mutant was desalted into 20 mM sodium citrate buffer (pH 4.2), and the protein concentration was adjusted to 50 µM. The protein solution was subsequently incubated at 48 °C for 0, 5, 10, 15, 30, 60, or 90 min. Following incubation, samples were analyzed by size-exclusion chromatography (SEC) using an ÄKTA Purifier 100 system equipped with a TSKgel G4000SW column (60 cm; Tosoh Bioscience), pre-equilibrated with the same buffer. The chromatographic fraction eluting at 12.1 mL after 90 min of incubation at 48 °C was collected and designated P1. This oligomeric fraction was subsequently characterized by atomic force microscopy (AFM) to assess its morphology and by time-resolved static light scattering to investigate its relaxation dynamics.

Protein concentrations were determined using the molar extinction coefficient of monomeric ovine prion protein (PrP) and are expressed as monomer equivalents throughout the study.

#### Atomic force microscopy (AFM)

AFM imaging was performed using a JPK NanoWizard 3 atomic force microscope operated in quantitative imaging (QI) mode. Measurements were carried out in 20 mM sodium citrate buffer (pH 4.2) using qp-BioAC cantilevers. AFM images were acquired to characterize the morphology and structural organization of the H190A P1 oligomers.

#### Time-resolved static light scattering measurements

Time-resolved static light scattering measurements were performed as previously described in (12). Briefly, H190A P1 oligomers were incubated at 50 °C at different protein concentrations, and the scattered light intensity was continuously monitored as a function of time to investigate the concentration dependent relaxation dynamic of the oligomeric assemblies.

### Modeling method

In this section, we present the kinetic model used to describe the depolymerization experiments of *P*1 oligomers from H190A, presented above. As mentioned in the Introduction, the dynamics observed in these experiments are unusual and, to the best of our knowledge, without a published counterpart: no aggregation-fragmentation model has been developed to explain them. Therefore, we need to introduce novel biological assumptions about the species and reactions involved. To remain biologically relevant and limit modeling possibilities, we assume a closed system in which PrP monomers do not degrade, so the model conserves mass (in monomers). Since the system is purified and PrP is the only species involved, we restrict ourselves to mass-action kinetics based on mechanistic interactions, with a total order of at most 3 per reaction. We thus exclude activation functions, enzyme-substrate dynamics, and other complex nonlinearities, as our goal is to identify key processes and a minimal set of non-linear interactions that yield the observed qualitative behavior.

The main novelty we introduce below is the existence of transient elements that are structurally unstable and quickly convert into biologically observable elements, monomers and aggregates. The objective of this section is to justify and write a model based on these assumptions, before showing how to use this model to fit the biological observations.

Following the classical Becker-Döring framework, we start by considering a population of monomers *M* and a population of aggregates *E*_*i*_ classified by size. From what is observed in Fig. 3, we assume that aggregates *E*_*i*_ are built on a species *S* that act as a base, and their size *i* is then defined as the number of dimers accumulating on this base. In particular, with this point of view, one can define *E*_0_ := *S*. Making *S* the seed of aggregates implies that it appears during the oligomerization phase of the experiment, as observed in Fig. S1 and Fig. 2, and that the shift of the peak observed experimentally is the result of extensions growing on these seeds. This assumption is still under investigation. The full list of all elements and reactions considered is presented in Fig. 5, and explanations and justifications of their introduction are given below.

**Figure 5:**
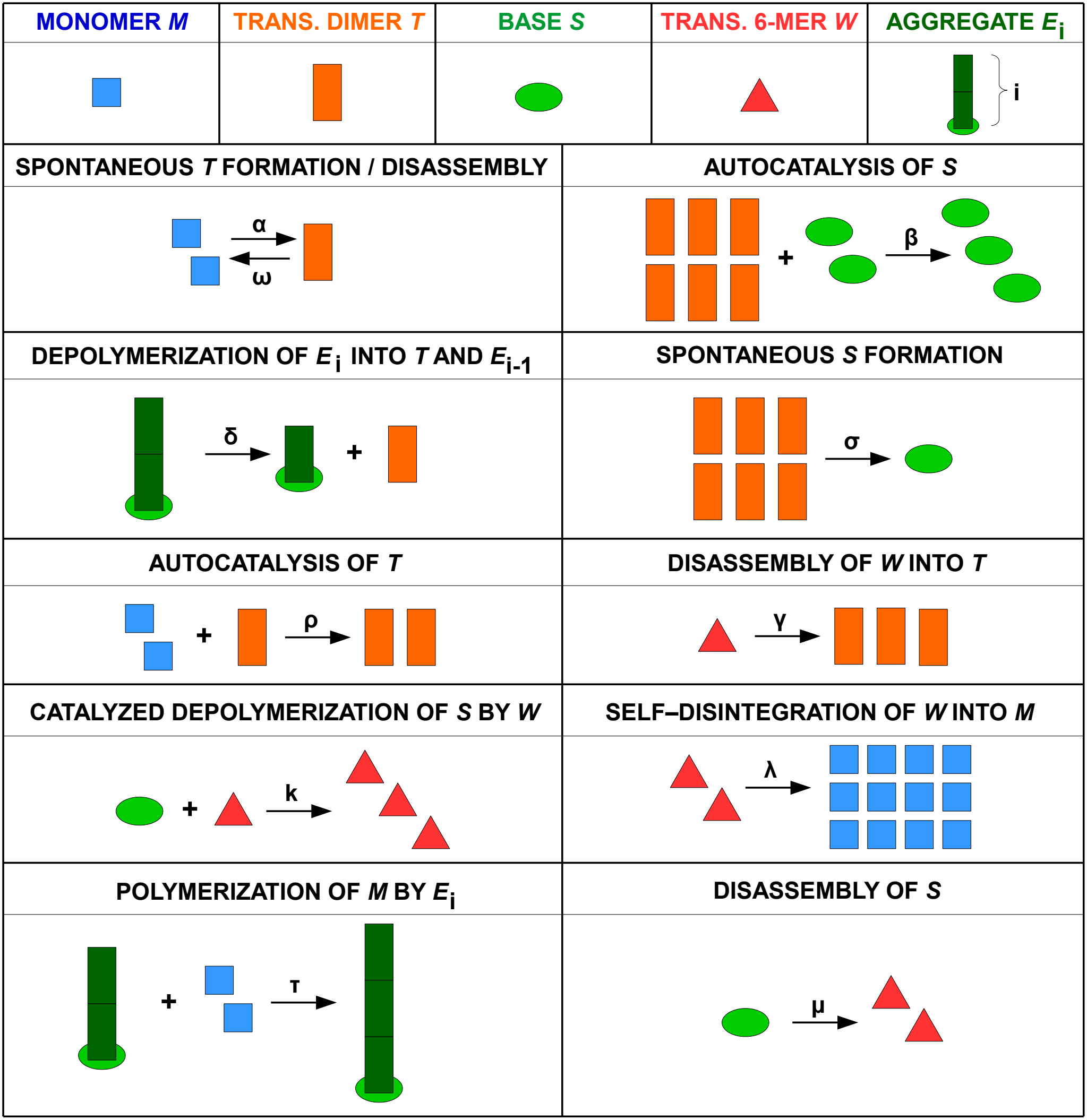
List of all species and their corresponding reactions. The first row presents all elements involved: monomers *M*, transient dimers *T*, bases *S*, transient 6-mers *W* and aggregates of size *i E*_*i*_. The other rows illustrate how those elements form, disassemble and interact. The reactions are shown with a description and their corresponding rates.

#### Transient dimer *T*

The accumulation of large species under the form of aggregates is the result of a conformational change for monomers, which naturally introduces an intermediate species in the aggregation process (22, 23). This intermediate species prevents the formation of oligomers by mutants that did not undergo this transient state, and evidence of its existence has been highlighted in experiments (16). Therefore, we introduce a transient dimer species *T*, made of two monomers *M* that spontaneously coagulate at a rate *α*. This dimer *T* autocatalyzes at rate *ρ*, and disassembles with a rate *ω*, which gives the following reactions:

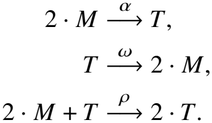

The spontaneous formation of *T* from monomers only prevails in the early stages of oligomer formation, when the pool of monomers is still large (24, 25). Therefore, *α* is much lower than the autocatalysis rate *ρ* so that *αM*^2^ << *ρM*^2^*T*. The autocatalysis reaction is of order 3, so that it reflects lumped kinetics for an unresolved multi-step mechanism. It can therefore be seen as an effective, coarse-grained rate law for cooperative growth, as in classical autocatalytic aggregation models (26–28). Introducing it allows more interesting dynamics, and is intended to allow a rapid increase of the average size when monomers are abundant. A large number of transient dimers *T* favors the formation of more complex structures that can increase the average size of oligomers, either by producing larger oligomers or by increasing the number of small oligomers, which in turn increases the SLS signal.

#### Base *S*

The base elements *S* assemble quickly in the early phase of the oligomerization experiment and their concentration stabilizes without accumulation of intermediate species, which suggests an autocatalytic formation of *S* (26, 27). We assume that *S* is formed by the assembly of 6 dimers *T*, making it a 12-mer, consistent with the existence of an oligomeric elementary brick of prion assemblies (6, 22). This assembly occurs spontaneously at rate *σ*. We do not model it as a six-body collision: the stoichiometry of the reaction is 6 *T* → *S*, but we assume an effective kinetic order of 3, so that the rate of the reaction is *σT* ^3^. This is a phenomenological choice, not a mass-action law; it reflects the assumption that the formation of *S* is limited by a slow nucleation step involving a few dimers, followed by a rapid completion to the 12-mer. Formation can also occur as a result of a cooperative mechanism with other bases *S* at a kinetic rate *β*. More precisely, similarly to the spontaneous assembly, we assume that this formation depends on the concentration of *S* at the order 2. All in all, this gives the following reactions:

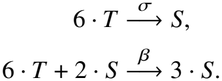

It is also challenging to biologically justify this dependency of the formation rate *β* on the concentration of bases *S*; but this assumption, combined with the autocatalysis of transient dimers *T*, can explain the rapid increase of the average oligomer size observed experimentally, and therefore the undershoot. Indeed, during this period of time, the accumulation of *T* favors this reaction and increases the number of seeds that can produce small, but numerous oligomers (3, 29). The combination of autocatalysis of *T* and autocatalysis of *S* was introduced to allow a rapid increase of the number of seeds. As shown below, it is the sole source of bistability in the model.

#### Transient 6-mer *W*

In order to explain the undershoot phenomenon observed in Fig. 4, we propose a more complex depolymerization process for *S* elements. To do so, we introduce an extremely unstable transient 6-mer species *W*, so that *S* can spontaneously depolymerize into two *W* objects at rate *µ*. A 6-mer *W* can disassemble either spontaneously at rate *γ* to release 3 transient dimers *T*, or by interaction with another *W* to release 12 monomers *M* at rate *λ*. Finally, we assume *W* can destabilize bases *S* and fragment it into two 6-mers *W* at rate *k*. These assumptions give the following reactions:

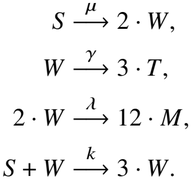

Throughout, *λ* denotes the rate at which *W* is consumed, so that the flux of the reaction 2 · *W* → 12 · *M* is *λW*^2^ /2 and 6*λW* ^2^ monomers are released per unit time, as in Eq. 1; the comparison of *λ* with the diffusion limit in Choice of parameters and scaling uses this same convention. The last reaction in particular is required, in the model, for the undershoot at high concentration (Table S2). Indeed, by inducing a catalyzed depolymerization of *S* elements, *W* reduces the number of aggregate seeds and contributes to reducing the average size of oligomers in the system, which similarly affects the SLS signal. This catalyzed fragmentation is a modeling hypothesis, analogous to secondary processes in filament kinetics (28), and to the monomer-induced depolymerization proposed for PrP by Doumic et al. (20), where a second monomeric species catalyzes the shortening of polymers. However, unlike in (20), the catalyst here is not a monomer but a transient 6-mer produced by the fragmentation of bases themselves, so that catalyzed fragmentation is autocatalytic and acts on aggregate seeds rather than shortening polymers of every size. Moreover, *W* decays through first-order reactions, which breaks the time-rescaling symmetry of (20), where every reaction is bimolecular, and allows the dynamics to depend on concentration.

#### *P*1 aggregate of size *E*_*i*_

As mentioned above, an aggregate *E*_*i*_ is structurally defined as a base *S* with an extension made of *i* dimers *T* (6, 29). The polymerization of *E*_*i*_ into *E*_*i*+1_ is described by a growth induced by the addition of two monomers *M* at rate *τ*. The depolymerization of *E*_*i* + 1_ to *E*_*i*_, on the other hand, is assumed to release a dimer *T* at rate *δ*. This introduced asymmetry is similar to previously modified Becker-Döring models presented in (12), and falls within the general Becker-Döring and nucleated-polymerization framework for prions (19, 30–35). We get the following reactions:

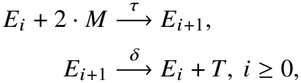

with the convention *E*_0_ := *S* mentioned above. Note in particular that, by construction, the monomer-equivalent size of an aggregate *E*_*i*_ is 2*i* + 12.

From these assumptions and reactions, we can construct the compartment model shown in Fig. 6, and the following system of ordinary differential equations:

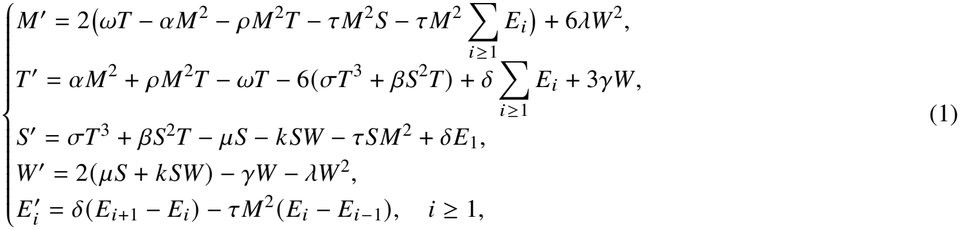

with the convention *E*_0_ := *S*. A direct computation shows that the total mass

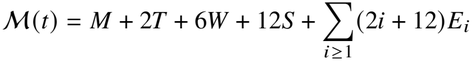

satisfies ℳ^′^ (*t*) = 0, so that ℳ (*t*) = *C*_0_ for all *t* ≥ 0, consistent with the *in vitro* experiment being performed in a closed environment.

**Figure 6:**
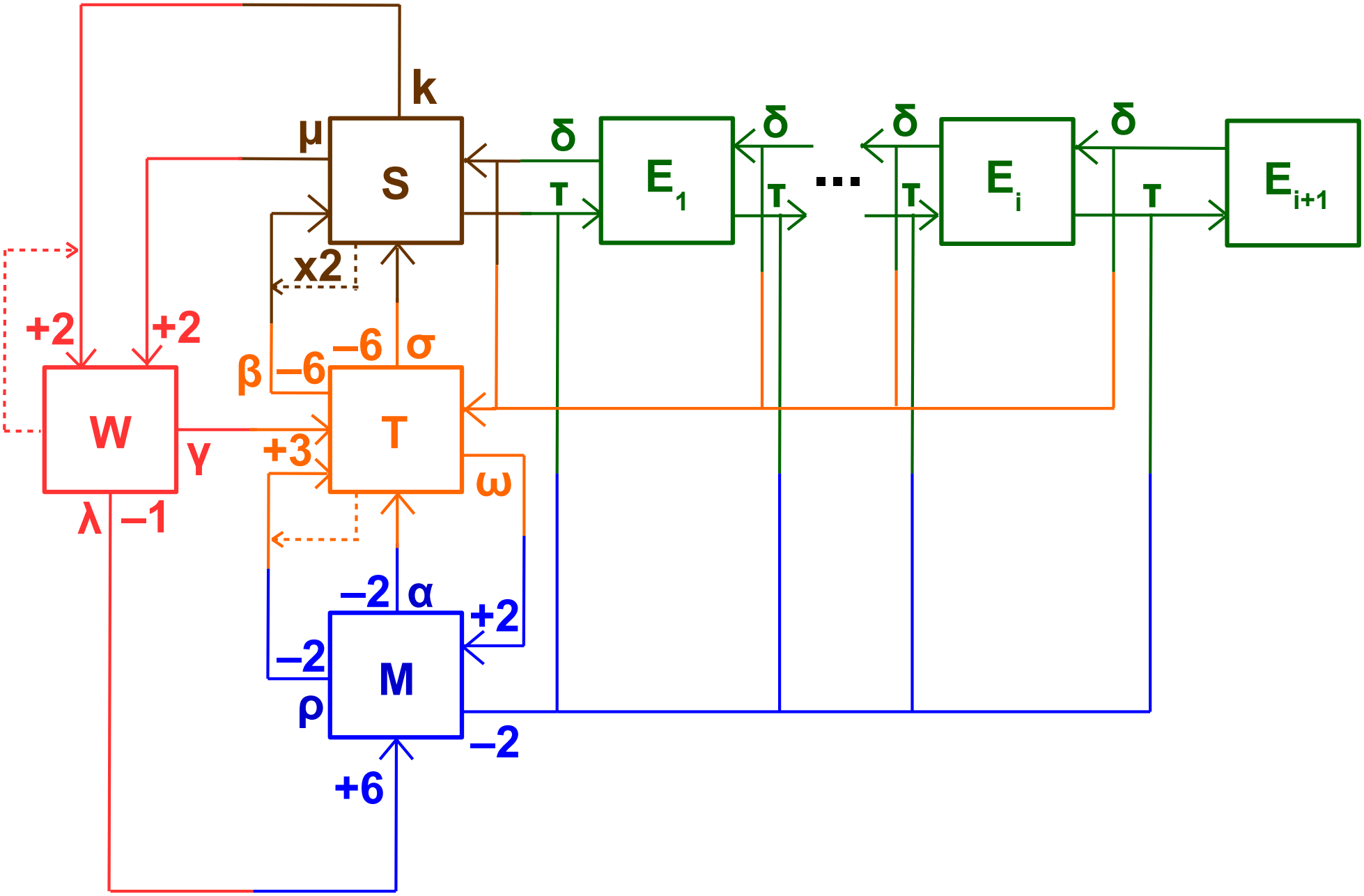
Diagram of the model presented in Eq. 1. Note that the main novelties and differences from a classical Becker-Döring model are the existence of the transient elements *T* and *W* which induce more complex dynamics, and the asymmetry introduced in the polymerization-depolymerization mechanism.

We now describe how the model presented above is implemented numerically and adapted to match experimental conditions, and how it is used to construct the second-order moment, which serves as an observable that can be compared qualitatively and quantitatively with the SLS signal from biological data. To this end, the numerical simulation is divided into two phases, as illustrated in Fig. 7.

**Figure 7:**
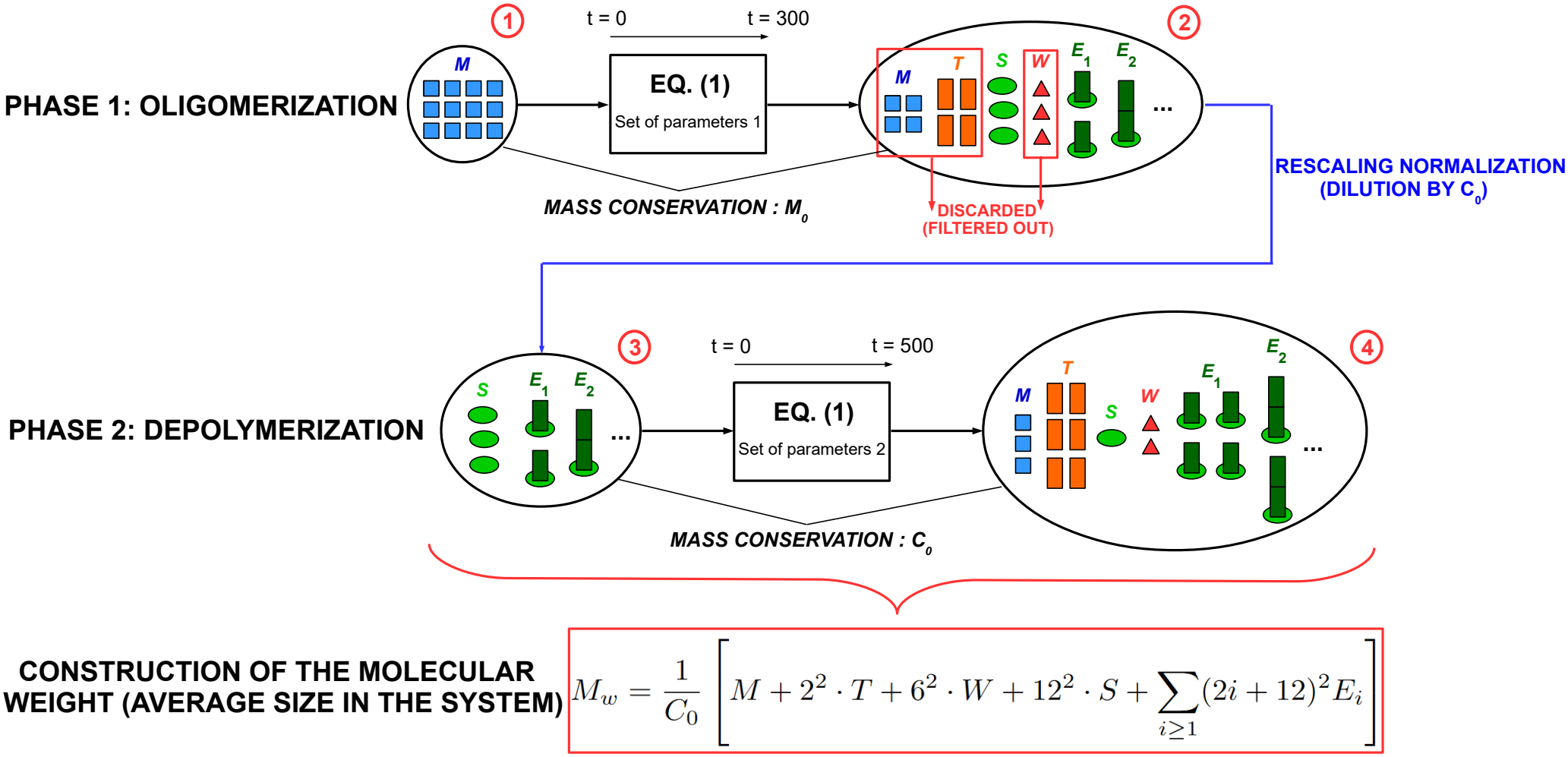
Illustration and description of the numerical scheme used to generate the molecular weight function *M*_*w*_ (*t*) compared with the SLS signal. The circled numbers refer to the composition of the sample, specified in Table 1.

For numerical simulations, the aggregate size is bounded by a maximum value *N* = 100, with the boundary equation 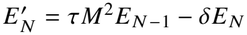, which preserves mass conservation. This truncation is also biologically motivated: SEC data indicate that P1 assemblies range from 20-mers to 60-mers (see Introduction), whereas *E*_*N*_ corresponds to a (2*N* + 12) = 212-mer, so that no significant amount of mass is expected in aggregates of this size. In the first step, an oligomerization phase is simulated, during which monomers assemble into increasingly complex structures. Eq. 1 is solved for 0 ≤ *t* ≤ 300, starting from an initial condition consisting exclusively of monomers; that is, we set *M* (0) = *M*_0_ = 100*µ*M (model units), while all structured species are initially taken to be zero. The final state of this phase is then used to initialize the depolymerization phase. In accordance with the experimental protocol, only structured species (namely the base species *S* and the aggregates *E*_*i*_) are retained, while monomers and transient intermediates are discarded. The resulting state is then rescaled to account for dilution by a factor *C*_0_, ensuring mass conservation after normalization, as detailed in Table 1. In other words, this procedure amounts to enforcing a proportional rescaling so that the total mass of structured species matches the prescribed diluted concentration *C*_0_. By keeping units consistent, it is possible to interpret *C*_0_ as a concentration of monomer-equivalent aggregates, so that individual concentrations of species can be measured in an equivalent concentration of monomers making up these species.

**Table 1:** Concentrations of the species contained in the sample at different steps of the numerical solving presented on Fig. 7.

| Sample state | Monomers *M* | Dimers *T* | Bases *S* | 6-mers *W* | Aggregates size *i* *E<sub>i</sub>* | Total mass |
|---|---|---|---|---|---|---|
| 1 | *M*<sub>0</sub> | 0 | 0 | 0 | 0 | *M*<sub>0</sub> |
| 2 | *M*<sub>1</sub> | *T*<sub>1</sub> | *S*<sub>1</sub> | *W*<sub>1</sub> | *E*<sub>*i*,1</sub> | *M*<sub>0</sub> |
| 3 | 0 | 0 | $\frac{C_0}{M_0}S_1$ | 0 | $\frac{C_0}{M_0}E_{i,1}$ | *C*<sub>0</sub> |
| 4 | *M*<sub>2</sub> | *T*<sub>2</sub> | *S*<sub>2</sub> | *W*<sub>2</sub> | *E*<sub>*i*,2</sub> | *C*<sub>0</sub> |

All simulations were performed in MATLAB R2024a (The MathWorks). The oligomerization phase was integrated with the stiff solver ode23s and the depolymerization phase with ode15s, using default tolerances (relative 10^−3^, absolute 10^−6^). Equilibria were located by scanning the mass-conservation equation in *W*\* for sign changes on a fine grid and refined with fsolve.

This processed sample is then used as the initial condition for the depolymerization phase. In this second stage, Eq. 1 is solved for 0 ≤ *t* ≤ 500 min, under a new set of parameters to emulate heating of the sample. More precisely, since heat favors instability and depolymerization processes, we change the first set of parameters so that *γ, τ, δ* and *k* increase, all other parameters being left unchanged. The evolution of each species is then tracked. Using the monomer-equivalent sizes introduced above, and noting that the conserved total mass of the system is now *C*_0_, we reconstruct the time evolution of the molecular weight during depolymerization, defined by

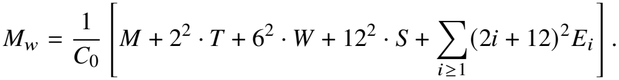

There exists an affine relationship between the experimental SLS signal and the computed molecular weight *M*_*w*_ (12), which can be written as

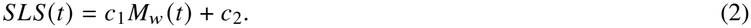

In particular, Eq. 2 enables a direct comparison between simulations and experimental measurements. Overall, Eq. 1, together with suitably chosen initial conditions and rescaling procedures, provides a consistent framework for describing the depolymerization experiment, yielding a mathematical observable that can be directly compared with experimental data and offering a mechanistic description of the underlying microscopic dynamics, which are not directly accessible experimentally.

### Choice of parameters and scaling

Choosing parameters for such a complex model is a challenge in its own right, since the molecular weight alone does not constrain all the rates (see Limitations and model identifiability). We therefore set the kinetic rates so that the model reproduces the main qualitative features of the data, using physical considerations as plausibility checks to keep them within biologically reasonable orders of magnitude. These rates are then kept fixed, and only three calibration parameters, the concentration scale *s* introduced below and the coefficients *c*_1_, *c*_2_ of Eq. 2, are fitted to the SLS data (see Quantitative comparison with the SLS data). We scale concentrations by 1 *µ*M and time by 1 min. The rate of association between two species is bounded by the diffusion limit of about 10^9^ M^−1^ s^−1^ (36), and up to 10^10^ M^−1^ s^−1^ when electrostatic interactions are included (37). Since 10^9^ M^−1^s^−1^ = 6 × 10^4^ *µ*M^−1^ min^−1^, this gives an upper bound of order 10^5^ *µ*M^−1^ min^−1^ for bimolecular rate constants (*α, λ, k*). Measured enzyme efficiencies fall well below this bound: the median *k*_cat_ /*K*_*M*_ is about 10^5^ M^−1^s^−1^ (≈ 6 *µ*M^−1^min^−1^), and most values lie between 10^3^ and 10^6^ M^−1^s^−1^ (38), while only a few enzymes approach the diffusion limit (39). Association of large, slowly diffusing assemblies such as the 6-mers *W* and the 12-mer bases *S*, which also have orientational and conformational requirements, is not expected to exceed these values. We therefore regard 10^−2^ to a few 10^2^ *µ*M^−1^ min^−1^ as a plausible window. Within it, *α* is intentionally at the low end, since spontaneous formation of *T* is assumed to be much slower than its autocatalysis, while *λ* and the heated value of *k* (≈ 4 × 10^6^ M^−1^s^−1^) lie in the upper tail of measured enzyme efficiencies, below the diffusion limit.

For third-order terms (*ρ, σ, β, τ*), we recall that *ρ* and *β* are effective rate laws that lump an unresolved multi-step mechanism, so the diffusion limit is not a rigorous bound for them. As a rough check, we treat one reactant as a pseudo-constant background of order 1 *µ*M, which turns a third-order constant in *µ*M^−2^ min^−1^ into an effective second-order constant of the same numerical value in *µ*M^−1^ min^−1^, and apply the window above. Values of *ρ, τ* and *β* then lie between 10^−1^ and a few 10^2^ *µ*M^−2^ min^−1^. The spontaneous formation rate *σ* is set well below this window (10^−4^) because it describes a rare nucleation event that must be slow compared with the cooperative pathway *β*.

First-order rates (*ω, µ, γ, δ*) describe conformational changes and dissociation of assemblies. We take 10^−2^ to 10 min^−1^ as a plausible range, based on the timescales of seconds to hours reported for the depolymerisation and disintegration of ovine PrP oligomers (11, 12). This range is empirical and is not derived from molecular vibrations, which occur on a much faster timescale.

Table 2 gives the default values. Phase 1 corresponds to the oligomerization of monomers at 48 °C, and phase 2 to the depolymerization of isolated P1 oligomers at 50 °C. We increase *γ, τ, δ* and *k* in phase 2 and keep the other parameters fixed, as a deliberate simplification. This change cannot be attributed to temperature alone: for a 2 K increase from 321 to 323 K, the Arrhenius equation (40) gives a rate increase of about 1.3-fold for an activation energy of 100 kJ mol^−1^ and about 6-fold for 800 kJ mol^−1^, the upper end of the range reported for protein unfolding (41). This is compatible with the change imposed on *γ*, but not with those imposed on *τ, δ* and *k*. The phase-2 rates should therefore be regarded as effective parameters, which may absorb differences between the assemblies forming during oligomerization and the isolated P1 oligomers that the model does not represent explicitly. The ablation study shows that this change is nonetheless required for the undershoot at high concentration (Table S2). Determining the origin of this change and the temperature dependence of each rate is left for future work.

**Table 2:** Parameter definitions and values used for numerical simulations in the model of H190A OvPrP *P*1 oligomers. Values separated by a dash correspond to different sets of parameters for phases 1 and 2.

| Parameter | Value chosen | Unit | Description |
|---|---|---|---|
| *α* | 10<sup>−2</sup> | *μM*<sup>−1</sup>· min<sup>−1</sup> | Spontaneous *T* formation rate |
| *ρ* | 0.7 | *μM*<sup>−2</sup>· min<sup>−1</sup> | Autocatalysis of *T* |
| *ω* | 0.1 | min<sup>−1</sup> | Disassembly of *T* |
| *σ* | 10<sup>−4</sup> | *μM*<sup>−2</sup>· min<sup>−1</sup> | Spontaneous *S* formation rate |
| *β* | 150 | *μM*<sup>−2</sup>· min<sup>−1</sup> | Autocatalysis of *S* |
| *μ* | 0.01 | min<sup>−1</sup> | Disassembly of *S* |
| *γ* | 5 / 8 | min<sup>−1</sup> | Disassembly of *W* into *T* (phase 1 / 2) |
| *λ* | 230 | *μM*<sup>−1</sup>· min<sup>−1</sup> | Self-disintegration of *W* into *M* |
| *k* | 10 / 250 | *μM*<sup>−1</sup>· min<sup>−1</sup> | Catalyzed depolymerization of *S* by *W* (phase 1 / 2) |
| *τ* | 0.1 / 0.8 | *μM*<sup>−2</sup>· min<sup>−1</sup> | Polymerization of *M* by *E<sub>i</sub>* (phase 1 / 2) |
| *δ* | 0.1 / 0.8 | min<sup>−1</sup> | Depolymerization of *E<sub>i</sub>* into *T* and *E*<sub>*i*−1</sub> (phase 1 / 2) |
| *N* | 100 | - | Maximal size of aggregates |

Because all reactions follow effective mass-action laws, the model has an exact scaling symmetry. The first-order rates are what break this symmetry when *C*_0_ alone is varied; in a purely bimolecular model such as (20, 21), changing *C*_0_ only rescales time. Multiplying the second-order rates (*α, λ, k*) by a factor *s* > 0 and the third-order rates (*ρ, σ, β, τ*) by *s*^2^, while keeping the first-order rates unchanged, is equivalent to replacing every concentration *x* by *s x*: the rescaled model at total concentration *C*_0_ produces exactly the dynamics of the original model at *s C*_0_, and *M*_*w*_, a ratio of moments, is unchanged. A single factor *s* therefore relates experimental and model concentrations, and is fitted to the data, absorbing the uncertainty on both the effective concentration of assembly-competent protein and the overall concentration scale of the rate constants. In particular, all bifurcation points scale as 1/*s*. Unless stated otherwise, concentrations are given in model units (*s* = 1).

## RESULTS AND DISCUSSION

In this section, we present analytical properties of the mathematical model and its equilibria, as well as numerical simulations that provide deeper insight into the different phases of the model and the behavior of its equilibria. We then compare the model with the SLS data and identify which observed features it reproduces and which it does not. Throughout this section, unless otherwise specified, we chose, for each parameter, the values presented in Table 2.

### Mathematical Analysis

We establish existence and uniqueness of a global solution to the model in Eq. 1, and derive asymptotic approximations of its equilibria in several parameter regimes. This gives further insight on the effect of every parameter on the long-term behavior of the solution, and is an important step in order to obtain the bifurcation diagram presented later in this section. All proofs are given in the Supplemental Material S2.

#### Well-posedness of Eq. 1

We start with the existence and uniqueness of a global solution for Eq. 1, given by the following proposition.

##### Proposition 1.

*For any set of positive parameters (α, β, γ, δ, λ, µ, ρ, σ, τ, ω, k, C*_0_), *and any initial condition (M*_0_, *T*_0_, *W*_0_, *S*_0_, (*E*_*i*_, 0)_*i*≥ 1_) *chosen in*

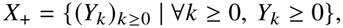

*such as*

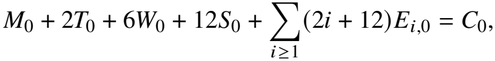

*Eq. 1 admits a unique global solution*.

*Furthermore, for all t* ≥ 0, (*M* (*t*), *T* (*t*), *W* (*t*), *S*(*t*), (*E*_*i*_ (*t*))_*i*≥1_) ∈ *X*_+_ *and*

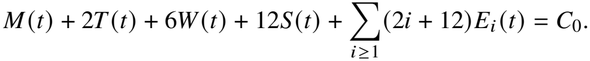

*Proof*. See S2. □

#### Analysis of the equilibria of the model

By definition, an equilibrium of the system (*M*\*, *T* *, *W*\*, *S*\*, 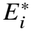) must satisfy

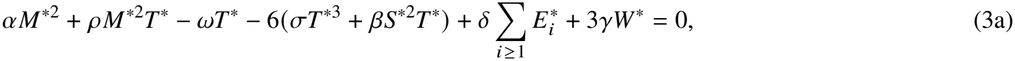

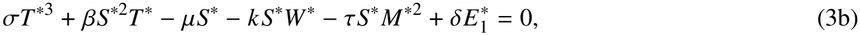

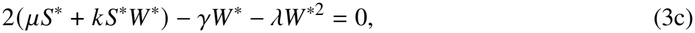

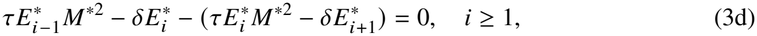

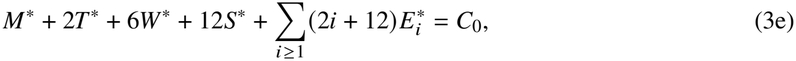

with the convention 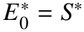. To the best of our knowledge, no closed-form expression of the equilibria is available, but our objective is to describe them as functions of *W*\*. Recalling what was said earlier, under the assumption that 6-mers are unstable and quickly convert into an observable species, it will be possible, by use of asymptotic approximations that are detailed below, to explain the long-term behavior of the other quantities when *W*\* is negligible compared with them. Furthermore, this description is enough to get the numerical results presented later in this section.

First note that it is impossible to get *W*\* = 0. In other words, in the long run of the depolymerization experiment, some residual 6-mers necessarily remain, as established by the following result:

##### Lemma 2.

*For any set of positive parameters (α, β, γ, δ, λ, µ, ρ, σ, τ, ω, k, C*_0_), *if (M*\*, *T* *, *W*\*, *S*\*, 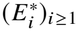) *is an equilibrium of Eq. 3, then W*\* > 0.

*Proof*. See S2. □

Now we give a more general expression of the equilibrium in terms of *W*\*.

##### Proposition 3.

*For any set of positive parameters (α, β, γ, δ, λ, µ, ρ, σ, τ, ω, k, C*_0_), *every equilibrium (M*\*, *T* *, *W*\*,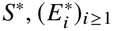

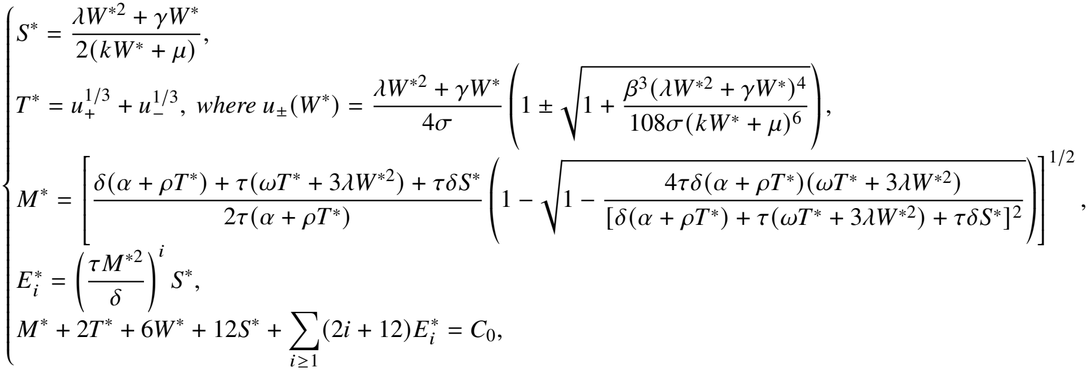

*where the last equation can be written in terms of W*\*. *In particular, a necessary condition for the existence of an equilibrium is*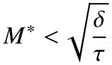.

*Proof*. See S2. □

Now we use asymptotics to give an approximation of the equilibria under certain assumptions.

##### Proposition 4.

*Under the following regime:*

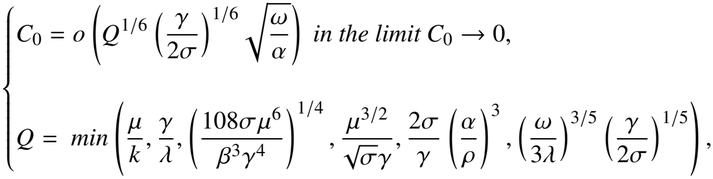

*one has:*

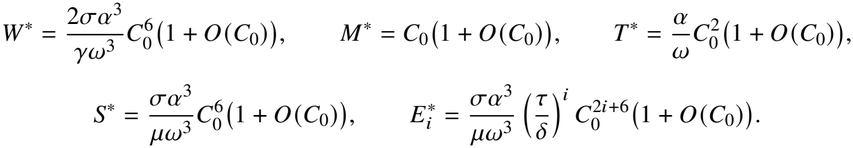

*In particular*, 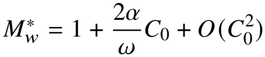.

*Proof*. See S2. □

For the parameters of Table 2, the minimum defining *Q* is attained by its fifth term, (2*σ*/*γ*)(*α*/*ρ*)^3^, so that *Q* ≈ 7.3 × 10^−11^; the factors *γ* and *σ* then cancel in the bound, which reduces exactly to 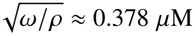. The concentration 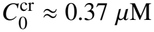 at which the two regimes exchange therefore lies just below this bound rather than well inside the regime *C*_0_ = *o*(·), so the agreement of 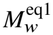 reported there should be read as marginal.

**Note:** We remind that *o* and *O* correspond to the Landau notation. We write 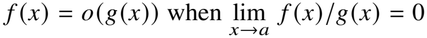, meaning that *f* is *negligible* compared to *g*(*x*) in the limit. Similarly, we write *f* (*x*) = *O*(*g*(*x*)) when there exists *K* ≥ 0 such that | *f* (*x*) | ≤ *K g*(*x*) for all *x* ∈ *D* _*f*_ ∩*D*_*g*_ (the constant is denoted *K*, the symbol *M* being reserved for the monomer concentration).

Note that the previous asymptotic approximation of *W*\* can be refined by solving the conservation equation explicitly, which gives

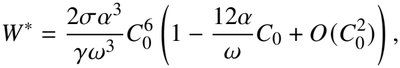

which in turn gives a more accurate and coherent approximation of *M*\*:

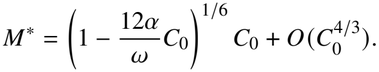

In particular, for low concentrations *C*_0_, the long-term proportion of monomers *M*\* in the sample is approximately 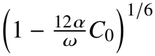, which confirms that monomers form the vast majority of elements at the end of the experiment.

When 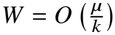, an approximation of the equilibrium remains reachable, although the admissible regime is more restricted and the resulting expression more involved, as established in the next proposition.

##### Proposition 5.

*Let* 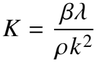 *and* 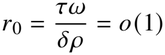, *and assume the following regime:*

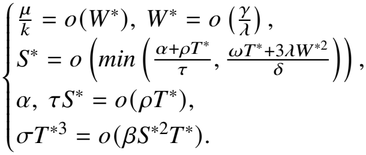

*Then*

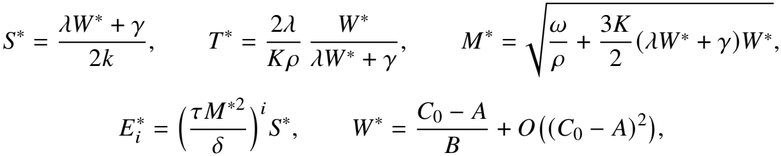

*where*

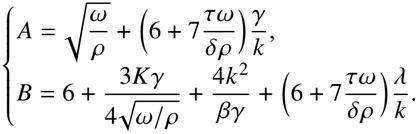

*Proof*. See S2. □

As we show later in this section, the regime described by Prop. 5 is achieved using the values in Table 2 and for higher concentrations *C*_0_ of monomer-equivalent species.

### Analysis of the oligomerization phase

We first investigate the behavior of the model during the oligomerization phase. To this end, Eq. 1 is solved using the phase 1 parameter set reported in Table 2 up to *t* = 300 min for different initial monomer concentrations *M*_0_. We focus on the evolution of the average molecular weight, the monomer concentration *M*, the concentrations of oligomers *E*_*i*_, and the final oligomer size distribution at the end of the oligomerization phase. The corresponding simulations are shown in Fig. S2. Although no experimental data are available for direct comparison during this phase, several biologically relevant observations can be drawn from these results.

First, the average molecular weight increases for every initial monomer concentration considered, confirming the progressive assembly of monomers into larger aggregates. As expected, larger initial values of *M*_0_ lead to the formation of more oligomers, allowing both their concentration and their average size to increase. The increase in molecular weight is particularly rapid during the initial stage of the process, when the monomer pool is largest, before gradually approaching a plateau.

Although their presence is only transient, 6-mers *W* play a central role in regulating the formation of bases *S* and oligomers *E*_*i*_. Their concentration exhibits a pronounced peak at very early times, coinciding with the rapid increase in molecular weight. As illustrated in Fig. 5, 6-mers are produced exclusively through the disassembly or catalyzed depolymerization of bases *S*. This suggests that, during the initial stage of the dynamics, the rapid formation of bases favors their subsequent disassembly. As 6-mers are released, they further promote the depolymerization of bases, creating a positive feedback mechanism that temporarily increases the concentration of *W*. This transient accumulation rapidly disappears as 6-mers are converted back into dimers *T* through disassembly or into monomers *M* through disintegration. At the same time, the reservoir of bases *S* becomes depleted because they either disassemble or are incorporated into oligomers, preventing any further accumulation of *W*. Consequently, the introduction of this transient intermediate provides an efficient mechanism for promoting aggregation while avoiding the long-term accumulation of intermediate species, in agreement with the experimental observations (Fig. 2).

The evolution of the monomer concentration further supports this interpretation. Monomers are initially consumed to form intermediate species, producing a rapid decrease in their concentration. As dimers disassemble and 6-mers catalyze the depolymerization of bases, monomers are temporarily released back into the system, leading to a short phase of partial recovery. Subsequently, the growing oligomers incorporate these newly available monomers, causing their concentration to decrease once again. Eventually, almost all monomers become incorporated into larger structures, leaving an insufficient amount of free material to sustain further assembly.

The dynamics of the oligomer population follow naturally from these mechanisms. The initial rapid increase in oligomer concentration is driven by the abundant pool of bases formed during the early stages. Since oligomers evolve only through aggregation and fragmentation, their behavior changes as free material becomes depleted. Fragmentation progressively dominates, releasing dimers into the system. During the transient accumulation of 6-mers, the number of oligomers continues to decrease because the pool of available seeds is shrinking, while the released 6-mers have not yet had sufficient time to regenerate the monomers and dimers required for further aggregation. Once these elementary species become available again, the remaining number of bases is too small to nucleate many new oligomers. Instead, the available material is preferentially incorporated into existing aggregates, leading to an increase in their size rather than in their number. This behavior is reflected in the final oligomer size distribution. As the initial monomer concentration increases, the distribution shifts toward larger oligomers, indicating that oligomerization produces a heterogeneous population spanning a broad range of sizes rather than a collection of predominantly small aggregates. This diversity in oligomer sizes provides the appropriate initial conditions for the depolymerization phase studied in the following section.

Overall, the oligomerization mechanism predicted by the model proceeds as follows. Monomers first assemble into intermediate species, namely dimers *T* and bases *S*. A fraction of the bases subsequently disassembles, releasing transient 6-mers *W*, which promote additional depolymerization of the remaining bases. While the population of bases decreases, surviving bases progressively stabilize into oligomers. As the transient 6-mers disappear, the monomers and dimers released during their lifetime are captured by the existing oligomers, causing the concentrations of elementary species to fall sharply. Once the supply of free material becomes exhausted, aggregation shifts from increasing the number of oligomers to increasing their size. These simulations therefore highlight the crucial regulatory role played by the transient 6-mers and provide the mechanistic basis for understanding the depolymerization dynamics presented in the next section.

### Equilibria of the depolymerization phase

In order to investigate the properties of the equilibria highlighted in S2, we also conduct a numerical analysis of their behavior. This section has three aims: (i) to compare the asymptotic approximations of the equilibria with their exact values over a range of monomer-equivalent concentrations *C*_0_; (ii) to determine their linear stability and the resulting bifurcation structure; and (iii) to characterize the oscillatory regime that appears at large *C*_0_.

We first introduce the following notations. Let 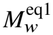 and 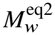 denote the equilibrium molecular weights given by the asymptotic approximations of Propositions 4 and 5, valid for *W*\* = *o* (*µ*/ *k*) and *µ*/*k* = *o* (*W*\*) respectively. Let 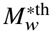 denote the exact equilibrium molecular weight of Proposition 3, obtained by solving the scalar conservation equation for *W*\*. Finally, let 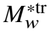 denote the time average of *M*_*w*_ (*t*) along a simulated trajectory of Eq. 1 once transients have decayed.

Figure S3 (Left) shows *W*\* as a function of *C*_0_ for the parameters of Table 2. For 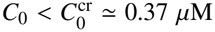 the equilibrium satisfies *W*\* = *o* (*µ* /*k*), whereas for larger concentrations the ordering reverses and *µ*/ *k* = *o* (*W*\*), in agreement with the two asymptotic regimes of S2. Accordingly (Fig. S3, Right), 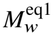 is accurate below 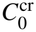, while 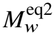 is accurate over an intermediate range of concentrations. Both approximations eventually lose accuracy at large *C*_0_.

Several observations emerge from the comparison between the asymptotic approximations and the bifurcation structure. First, as established theoretically, 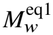 and 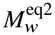 provide accurate estimates of the time-averaged molecular weight 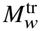 over complementary ranges of *C*_0_. 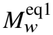 performs best below 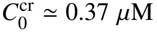, where *W*\* remains negligible compared with *µ*/*k* (Fig. S3, Left), whereas 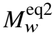 becomes accurate at intermediate concentrations, where *W*\* is larger than *µ*/*k*.

For large values of *C*_0_, both approximations lose accuracy, and 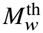 and 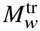 no longer coincide: above *C*_0_ ≈ 3.2 *µ*M, 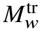 rises much faster than 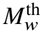, reaching about 7.3 at *C*_0_ = 5 *µ*M against about 4.5 for the equilibrium (Fig. S3, Right). This divergence coincides with the loss of stability of the equilibrium. The real part of the leading eigenvalue of the Jacobian crosses zero at 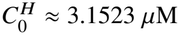 (Fig. 8, Left), and beyond this point trajectories converge to a stable limit cycle, whose extrema bracket 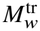 in the bifurcation diagram (Fig. 8, Right). Three observations identify this transition as a supercritical Hopf bifurcation (Fig. 9). First, the amplitude of the cycle grows continuously from zero as 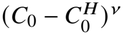 with *v* = 0.522 ± 0.003, close to the square-root law; its square is linear in *C*_0_ and vanishes at *C*_0_ = 3.157 *µ*M, within 0.14% of the value obtained from the Jacobian spectrum. Second, the period at onset matches the value 2*π*/ *ω*_*H*_ ≈ 1.10 min predicted by the critical eigenvalue pair ± *i ω*_*H*_. Third, the three initial conditions tested converge to the same attractor at every *C*_0_, and none of them reveals a limit cycle below 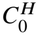, so we find no evidence of coexisting cycles, as a subcritical bifurcation would produce.

**Figure 8:**
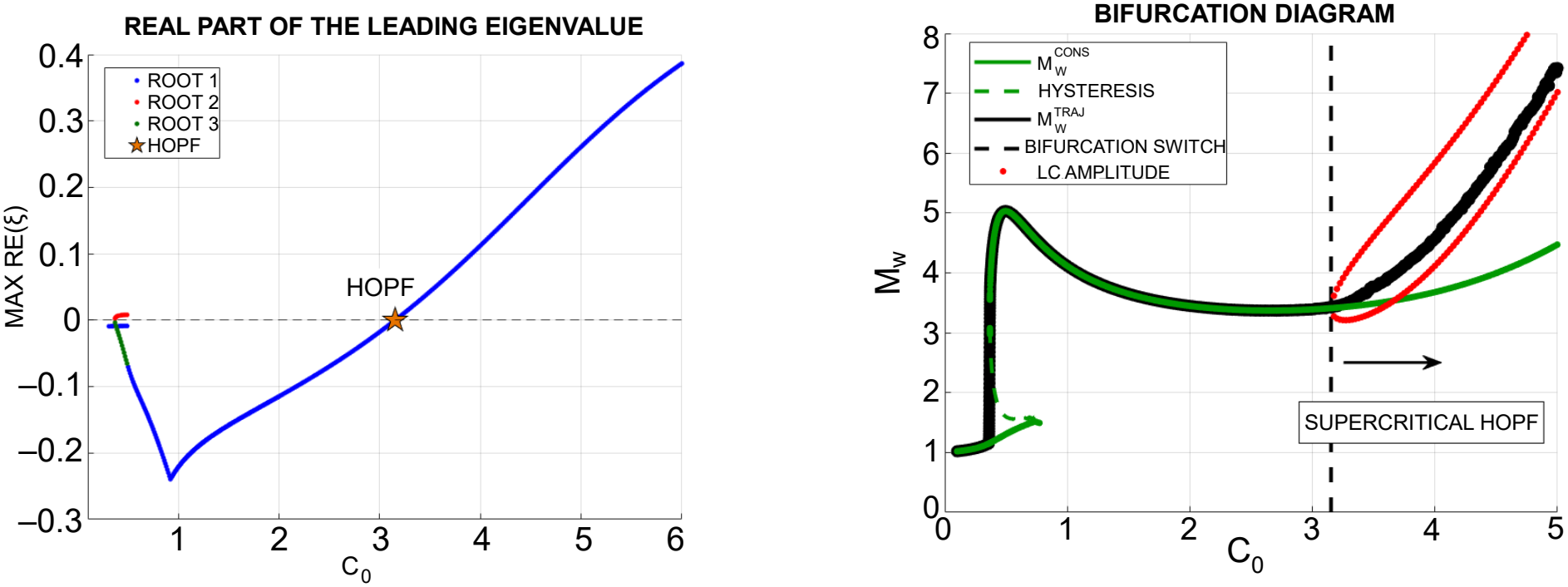
**Left:** Real part of the leading eigenvalue *ξ* of the Jacobian of Eq. 1, evaluated at each equilibrium, as a function of *C*_0_. Eigenvalues are denoted *ξ* throughout, the symbol *λ* being reserved for the self-disintegration rate of *W*; likewise the Hopf frequency *ω*_*H*_ below is unrelated to the disassembly rate *ω* of *T*. Two features stand out. First, at 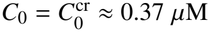, three equilibria coexist (roots 1-3), two stable and one unstable, which produces hysteresis. Second, at 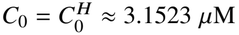, the leading eigenvalue crosses the imaginary axis and the equilibrium loses stability, consistent with a Hopf bifurcation. **Right:** Bifurcation diagram of Eq. 1 for the parameter values given in Table 2. Hysteresis emerges at 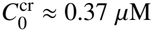, where two stable equilibria coexist and are separated by an unstable equilibrium (dashed). At 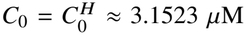, a supercritical Hopf bifurcation gives rise to stable limit cycles (see Figs. 9, 10 and S4); red dots are the minimum and maximum of *M*_*w*_ on the cycle. Above 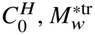 is the average of *M*_*w*_ over the cycle and increasingly diverges from the equilibrium value 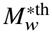. The equilibrium molecular weight is thus non-monotonic in *C*_0_, with a local maximum near 0.7 *µ*M and a local minimum near 2.7 *µ*M.

**Figure 9:**
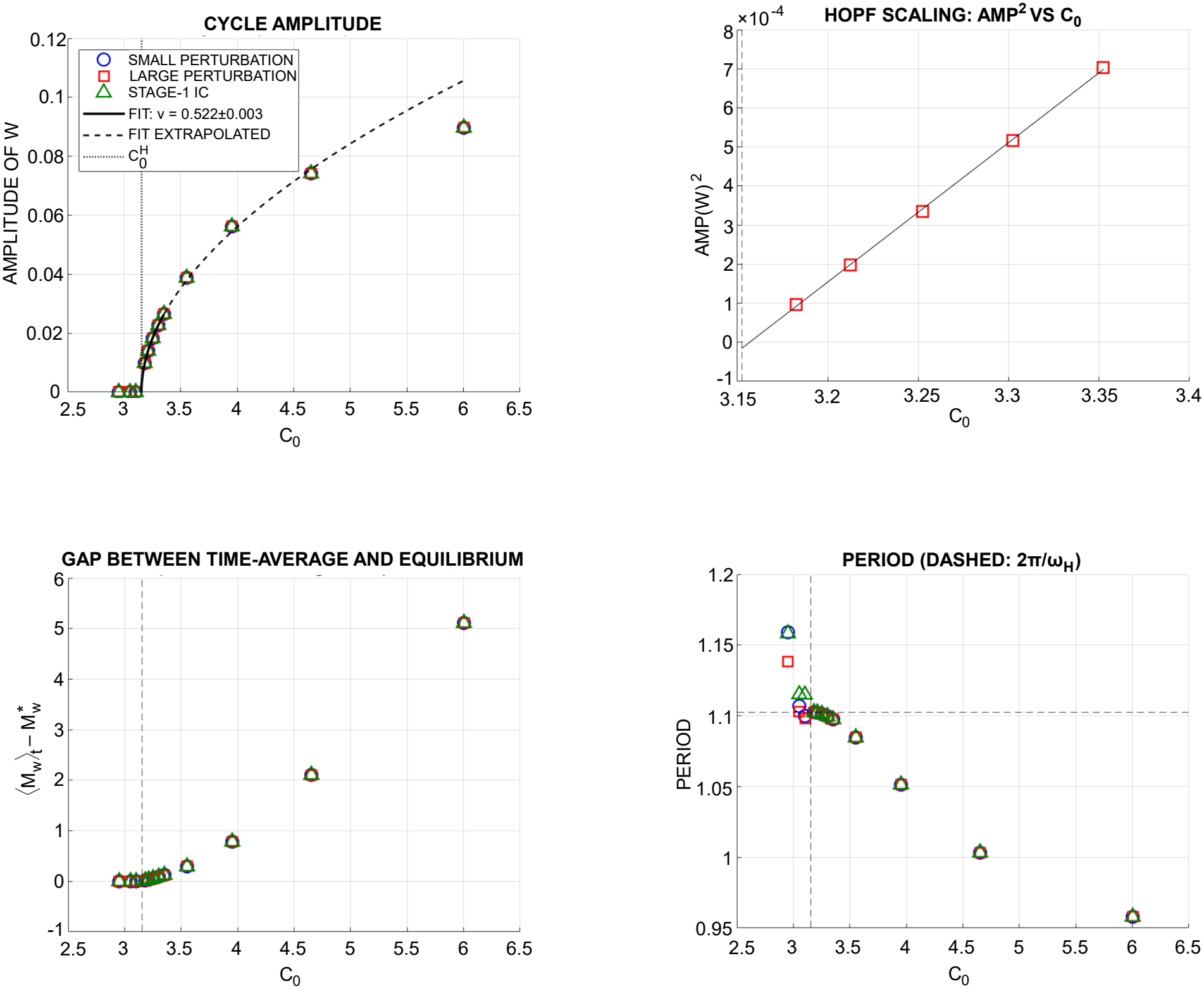
Supercritical Hopf bifurcation at 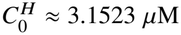. Each value of *C*_0_ is simulated from three initial conditions: *small perturbation*, the equilibrium with relative random noise of ± 0.01% on every variable, to test local stability; *large perturbation*, the equilibrium with relative random noise of up to ± 50%, reduced if necessary to keep the free monomer concentration positive, to search for other attractors; and *stage-1 IC*, the polymerized state obtained at the end of Phase 1. Amplitudes are measured as max − min over the final 200 min of each run. **Top left:** Amplitude of *W* on the attractor. Below 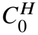, all three initial conditions converge to the equilibrium, so no limit cycle coexists with it. Above 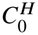, the amplitude grows continuously from zero; a free power-law fit near onset gives *A* 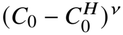 with *ν* = 0.522 ± 0.003, consistent with the square-root growth of a stable limit cycle born at a supercritical Hopf bifurcation. The three initial conditions coincide at every *C*_0_, indicating a single attractor. **Top right:** Squared amplitude near onset. The points are linear in *C*_0_ (*R*^2^ = 0.9996), and the fit vanishes at *C*_0_ = 3.157 *µ*M, within 0.14% of the value of 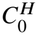 obtained independently from the Jacobian spectrum. **Bottom left:** Difference between the time-averaged molecular weight 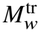 and the equilibrium value 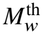. It vanishes below 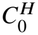 and grows continuously above it, following the growth of the limit cycle. **Bottom right:** Period of the oscillations. The dashed line is the period 2*π*/*ω*_*H*_ ≈ 1.10 min predicted at onset from the critical eigenvalue pair ±*i ω*_*H*_. Just above 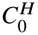 the measured periods coincide with this value, showing that the cycle originates from this pair. Further from onset the period decreases, consistent with the increase of Im(*ξ*) along the branch. Points below 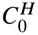 correspond to decaying transients rather than limit cycles.

On the cycle, 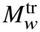 is the time average of *M*_*w*_, and there is no reason for this average to equal the equilibrium value. Since *M*_*w*_ is a linear function of the state *x*, 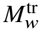 is the value of *M*_*w*_ at the time-averaged state ⟨*x*⟩. Averaging Eq. 3 over one period gives ⟨ *f* (*x*)⟩ = 0, but because *f* is nonlinear, *f* (⟨*x*⟩) ≠ 0 in general, so ⟨*x*⟩ differs from the equilibrium *x*\*. Expanding *f* to second order around *x*\* shows that ⟨*x*⟩ − *x*\* = *O*(*A*^2^), where *A* is the amplitude of the cycle. Near onset, the gap 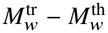 should therefore vanish at 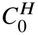 and grow like *A*^2^, that is, linearly in 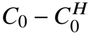. Fig. 9 (bottom left) agrees with this prediction: the gap is zero below 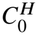, remains small just above it, and then grows continuously, faster than linearly far from onset, where higher-order terms become important, reaching about 5 at *C*_0_ = 6 *µ*M. The divergence between the attractor and the equilibrium is therefore a generic consequence of the Hopf bifurcation, not a specific feature of high-dimensional systems.

Far from onset, the cycle is large and strongly distorted, and its projections onto coordinate planes such as (*W, S*) or (*W, M*_*w*_) need not surround the equilibrium (Fig. 10): whereas a periodic orbit of a planar system must enclose an equilibrium, no such constraint holds for projections of a cycle in higher dimension. For 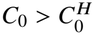, the long-term molecular weight thus oscillates with a period of about one minute (Figs. 9 and S4) around a mean value higher than its equilibrium value, which may account for the fast fluctuations of the SLS signal observed at high concentrations (Fig. 4).

**Figure 10:**
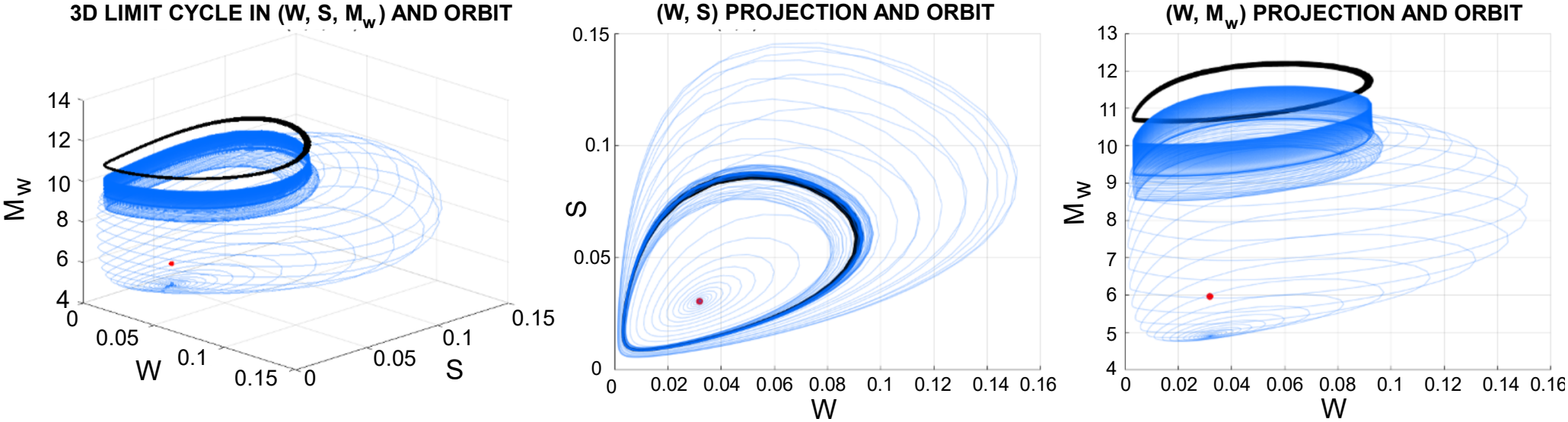
Limit cycle in the (*W, S, M*_*w*_) space and its projections onto the (*W, S*) and (*W, M*_*w*_) planes, for the parameters in Table 2 and *C*_0_ = 6 *µ*M, together with an orbit starting near the equilibrium. The red point is the equilibrium (*W*\*, *S*\*, 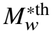) obtained by solving the conservation equation. The orbit spirals away from the unstable equilibrium and converges to the limit cycle (black). At this concentration, far from the Hopf point, the cycle is large and distorted, and its projections need not surround the equilibrium: unlike in a planar system, a periodic orbit in higher dimension is not required to enclose an equilibrium in every projection. The mean of *M*_*w*_ along the cycle lies above 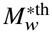, as in Fig. S3.

Finally, Fig. 8 (Right) reveals a bistable range of concentrations, between 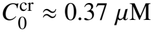 and about 0.77 *µ*M, in which two stable equilibria coexist, separated by an unstable one (see also the zoom in Fig. 11, Left). Within this range, the long-term behavior of the system cannot be inferred from the total concentration *C*_0_ alone; it also depends on the initial distribution of structures, which determines the basin of attraction the system starts in. The switch between the two branches is visible in Fig. S3: at 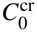, both *W*\* (Left) and 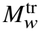 (Right) jump abruptly, as enough bases and dimers are present for the autocatalytic pathways to sustain larger aggregates. Because the long-term state is not determined by *C*_0_ alone in this range, hysteresis is a possible source of non-monotonic dependence of the long-term molecular weight on *C*_0_. Fig. 11 illustrates this possibility: when dimers and 6-mers each make up 10% of the initial mass and the initial fraction of bases is varied slightly between concentrations, the system converges to the high branch at *C*_0_ = 0.37 and 0.50 *µ*M but to the low branch at 0.40 *µ*M, giving a high-low-high ordering qualitatively similar to that of the lowest concentrations in Fig. 4. These initial compositions differ only in the initial fraction of bases, by less than one percent of the total mass, a variation that may lie within the variability of the experimental preparation and remains to be verified experimentally.

**Figure 11:**
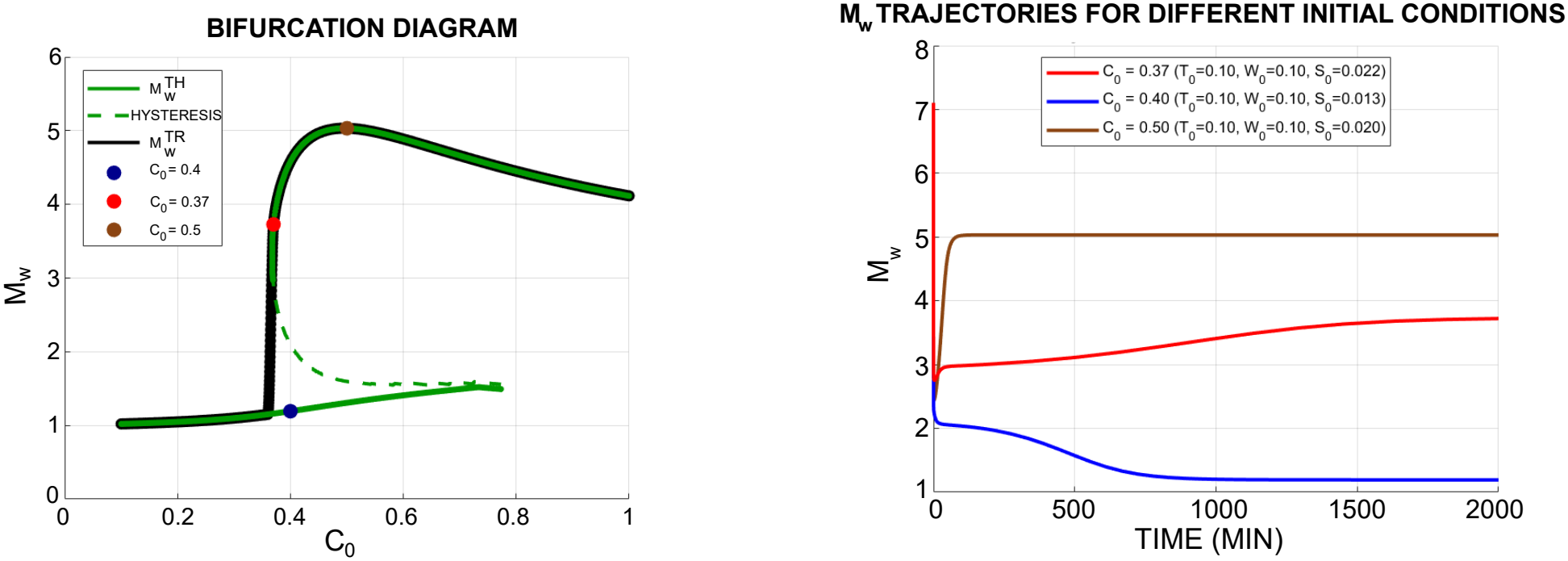
Non-monotonic long-term molecular weight for selected initial compositions near the hysteresis. **Left:** Bifurcation diagram of Fig. 8, zoomed on the hysteresis region. The solid line is the equilibrium branch 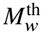, the dashed line is the unstable branch, and the black curve is the long-time value 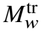obtained from simulated trajectories. Three concentrations close to the hysteresis are highlighted: *C*_0_ = 0.37 (red), 0.40 (blue) and 0.50 *µ*M (brown). **Right:** Time evolution of *M*_*w*_ for these three concentrations (same color code). Initial conditions are given as fractions of *C*_0_: *T*_0_ = *W*_0_ = 0.10 for all three, and *S*_0_ = 0.022, 0.013 and 0.020, respectively, the remaining mass being in monomers *M*. With these initial compositions, the red and brown curves reach the high branch while the blue curve settles on the low branch, so the final *M*_*w*_ is non-monotonic in *C*_0_ (high, low, high). This shows that hysteresis can produce a non-monotonic dependence of the long-term molecular weight on *C*_0_, resembling the ordering at the lowest concentrations of Fig. 4. Only the initial fraction of bases differs between the three concentrations, by an amount that may lie within experimental variability; with the idealized protocol composition (*T*_0_ = *W*_0_ = 0, identical for all *C*_0_), this ordering is not reproduced (Fig. 12).

To determine which initial compositions select each branch, we computed 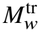 over a grid of *C*_0_ and of the initial fraction of free monomers *M* (0)/*C*_0_, the remainder of the mass having the composition obtained at the end of the oligomerization phase, as seen in Fig. 12 (Left). Below *C*_0_ ≈ 0.37 *µ*M, all initial conditions converge to the low branch (see also Fig. S5). Above it, the boundary between the basins of attraction remains vertical up to *M*(0)/ *C*_0_ ≈ 0.7 and then bends: only initial conditions dominated by free monomers, from about 70% near *C*_0_ = 0.37 *µ*M to nearly 100% near 0.77 *µ*M, reach the low branch, whose basin vanishes above *C*_0_ ≈ 0.77 *µ*M. The experimental condition, *M* (0) = 0, therefore always relaxes to the high branch above 0.37 *µ*M, and for the composition produced by the experimental protocol the model does not reproduce the ordering observed at low concentrations: along *M* (0) = 0, 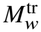 is maximal near 0.5 *µ*M, where the data show a minimum. The non-monotonicity in Fig. 4 therefore requires either small sample-to-sample variations in the initial composition, as in Fig. 11, or an additional process (see Limitations and model identifiability).

**Figure 12:**
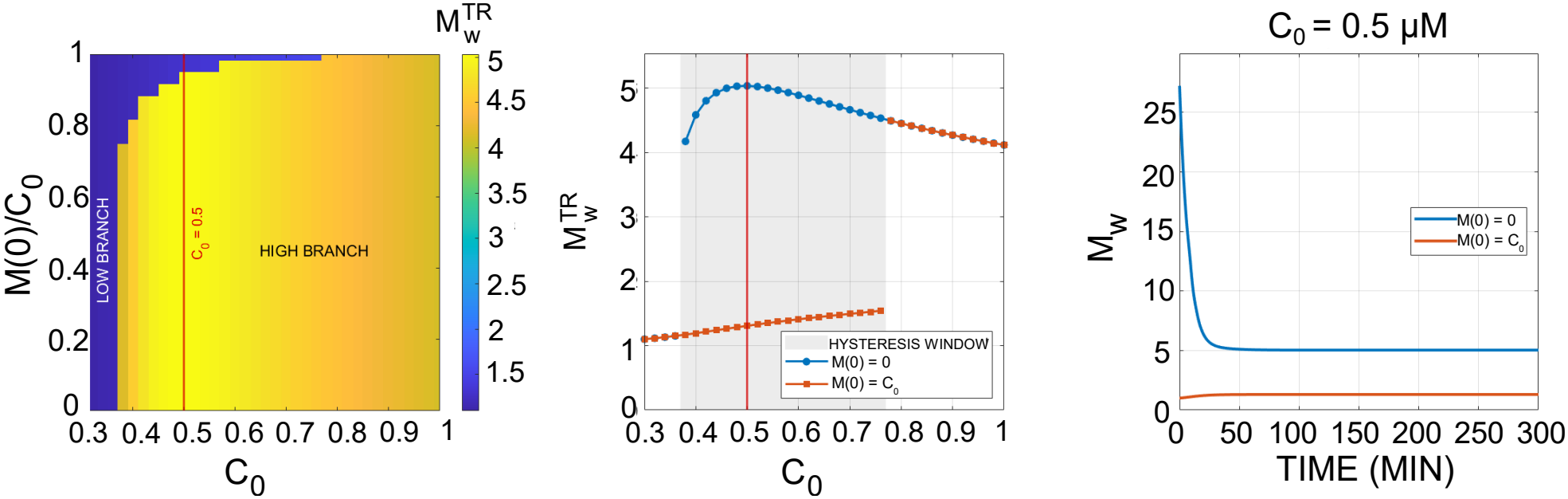
Bistability as a testable prediction. **Left:** Basins of attraction: long-term molecular weight 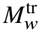 as a function of the total concentration *C*_0_ and of the initial fraction of free monomers *M* (0) /*C*_0_, the remainder of the mass having the composition obtained at the end of the oligomerization phase. 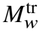 is averaged over the last 10% of a 4000-min depolymerization run. Dark blue: low branch; yellow: high branch. The experimental condition corresponds to *M* (0) = 0. **Middle:** 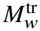 reached from *M*(0) = 0 (circles) and from *M* (0) = *C*_0_ (squares), i.e. the bottom and top rows of (Left). In the shaded range (0.37 ≤ *C*_0_ ≤ 0.77 *µ*M), the two starting states relax to different branches. **Right:** Time evolution of *M*_*w*_ at *C*_0_ = 0.5 *µ*M (red line in Left and Middle) from both starting states: *M* (0) = 0 relaxes to *M*_*w*_ ≈ 5.0, whereas *M*(0) = *C*_0_ remains at *M*_*w*_ ≈ 1.3. Parameters of Table 2.

The bistability nevertheless yields a direct experimental prediction. For 0.37 ≤ *C*_0_ ≤ 0.77 *µ*M (model units), an isolated P1 sample and pure monomers incubated at the same concentration and temperature relax to different states, as seen in Fig. 12 (Middle). At *C*_0_ = 0.5 *µ*M, 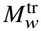 reaches about 5.0 from *M*(0) = 0 but only 1.3 from *M*(0) = *C*_0_ (Fig. 12 Right), a four-fold difference readily detectable by SLS. The mechanism is a seeding effect: bases present in the initial sample sustain their own autocatalytic formation, whereas monomers alone nucleate too slowly at these concentrations. Comparing the depolymerization of isolated P1 with the incubation of monomers under identical conditions would therefore directly test the existence of the bistable regime. A comparable dependence on the starting state has been reported for wild-type OvPrP, whose P3 assemblies accumulate when starting from monomers but not during the depolymerization of P1 (10, 13).

Bistability can therefore explain the ordering observed at low concentrations only if the initial composition varies slightly between samples, and it yields a direct experimental test.

### Biological interpretation of the depolymerization phase

We now follow the concentrations of the different species for several initial concentrations *C*_0_, in order to propose a biological interpretation of the mechanisms that could underlie the regimes identified in the bifurcation diagram (Fig. 8).

The depolymerization phase (Figs. S6 and 13) shows how the fate of the system depends on the amount of available material. At low initial concentrations 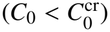, fragmentation dominates over aggregation in the model: the monomer pool grows steadily, 6-mers *W* and dimers *T* remain too scarce to nucleate stable bases *S*, and the system relaxes to a state dominated by monomers and a few dimers, with virtually no larger oligomers. In the near-critical case *C*_0_ = 0.3 *µ*M, the dimer concentration keeps increasing slowly, which suggests that the switch to the upper branch could occur once enough dimers accumulate to assemble bases and seed larger oligomers. At higher concentrations, by contrast, enough material is available for bases to reassemble and act as seeds, so that aggregation and fragmentation continuously compensate each other. This produces an undershoot of the average molecular weight and, above the Hopf point 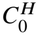, sustained, tightly spaced oscillations, which could correspond to the fast fluctuations of the experimental SLS signal. In this regime, the initially broad size distribution is not maintained: after an intense fragmentation burst, the system settles into a population of smaller but more numerous oligomers, sustained by a persistent population of bases *S* and dimers *T*.

If this mechanism operates *in vitro*, the persistence of the aggregated state would rely on the number of nucleation-competent species rather than on the length of individual assemblies, amounting to a shift from size to number. Such a shift would be consistent with the growing body of evidence that small oligomeric assemblies, rather than large fibrils, are the most infectious and neurotoxic prion species and accumulate as the disease progresses (3). More generally, a larger number of fragments would increase the number of free ends and seeds available for propagation, a well-documented amplification mechanism for prion-like assemblies. This correspondence remains hypothetical and qualitative, however. It would need to be tested experimentally, for instance by tracking the size distribution of H190A oligomers by SEC or AFM during depolymerization at concentrations below and above 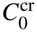^r^. Moreover, the model does not account for toxicity or for the cellular environment, and the role of large fibrils, possibly protective through sequestration, is still debated.

### Quantitative comparison with the SLS data

To compare the model with the SLS measurements of Fig. 4, we kept all kinetic rates at the values of Table 2 and fitted three quantities: the concentration scale *s* and the two coefficients *c*_1_, *c*_2_ of the affine map in Eq. 2, shared by all 7 concentrations since the calibration was kept identical across experiments. The experimental signal was summarized by medians over 2-min bins between 2 and 200 min, the first 2 min, corresponding to the temperature jump, being discarded; the model was averaged over the same bins. For a given *s, c*_1_ and *c*_2_ follow from a weighted linear least-squares problem in which each curve receives the same total weight, and *s* was obtained by a bounded one-dimensional minimization of the weighted root-mean-square (RMS) residual. To compare the shapes of the transients, we measured on each curve the long-term level (mean over 150-200 min), the time and depth of the first local minimum after the initial drop, and the maximum rise above the long-term level after this minimum (see Supplemental Material, Section S7).

The best fit is obtained for *s* ≈ 2.34, which reduces the weighted RMS residual from 514 (*s* = 1) to 290 SLS units (Fig. 14 and S7). With this scaling, the bifurcation points of Fig. 8 correspond to experimental concentrations of about 0.16 *µ*M (hysteresis) and 1.35 *µ*M (Hopf bifurcation). The bistable range of Fig. 12 (0.37-0.77 *µ*M in model units) thus corresponds to about 0.16-0.33 *µ*M, just below the concentrations tested here. Because *s* is correlated with the polymerization rate and the model does not capture the low-concentration dynamics, this location is only indicative; the robust prediction is the existence, at low concentration, of a range in which isolated P1 and pure monomers relax to different states. The model reproduces the rapid initial decrease of the signal and the ordering of the long-term levels between 2 and 8 *µ*M, and produces an undershoot at high concentrations (Fig. 14). The model deviates from the data by 70 to 350 units in this range. Below 1 *µ*M, however, the predicted long-term level is nearly independent of *C*_0_ and lies 150 to 510 units above the data.

The transients reveal a more fundamental difference (Fig. 14). In the data, the first minimum occurs 12 to 25 min after heating at every concentration, and the nature of the transient changes with concentration: at low concentrations (0.41-1 *µ*M), the signal rises 650 to 750 units above its long-term level after the first minimum, whereas at high concentrations (4-8 *µ*M) it falls 220 to 520 units below it, with a crossover around 2 *µ*M. The model captures only the second behavior. Its undershoot is two to three times deeper than observed at 4-8 *µ*M, its timing varies strongly with concentration, from 48 min at 2 *µ*M to 6 min at 8 *µ*M, and it produces no rise above the long-term level at any concentration. At 6 and 8 *µ*M, which correspond to model concentrations well above the Hopf point, the simulated signal keeps increasing slowly as trajectories approach the limit cycle.

A transient timescale of about 20 min that barely depends on *C*_0_ suggests control by a first-order process, whereas the corresponding dynamics of the model depend on concentration through its higher-order reactions. To test whether the low-concentration overshoot could be obtained with other parameter values, we refitted the rates with the largest influence at low concentration (*ω, µ, β, γ, k*) on the three lowest concentrations, and sampled 10^4^ parameter sets within a factor of ten either side of the reference values (Supplemental Material, Sections S7-S8, Table S1). The refit converged from all starting points to a solution without transient, and only 10 of the 9988 valid sets (0.1%) produced a dip followed by a rise; their rise reached at most half the observed amplitude (0.10 against 0.20, in units of the initial drop) and peaked too early, and none retained the undershoot at 8 *µ*M (Fig. S8). Within the sampled window, the transients of the model trade undershoot against rise, and the low-concentration rise is not reproduced.

Removing single components, with the remaining rates fixed at their reference values (Table S2, Fig. S9), shows that *S* autocatalysis is the sole source of bistability, that the undershoot at high concentration requires the 6-mer *W*, its catalyzed depolymerization of *S*, and the change of rates between phases, and that *T* autocatalysis is required only for sustained oscillations.

Releasing two monomers instead of a dimer upon depolymerization preserves all these behaviors.

### Limitations and model identifiability

The model has five main limitations. First, it does not produce the rebound above the long-term level observed at low concentrations, nor the transient timescale of about 20 min that barely depends on concentration, which points to a missing slow process, possibly a first-order conformational conversion of the assemblies. Second, the simulated oscillations above the Hopf point are sustained, whereas the fast spikes of the experimental signal occur as brief, isolated trains. Third, the oligomerization phase depletes monomers faster than observed by SEC, which affects the composition of the simulated P1 sample and may explain the underestimated initial amplitude of the signal. Fourth, the change of rates between the two phases, required for the undershoot at high concentration (Table S2), exceeds what the 2 K temperature increase between oligomerization and depolymerization can explain, and remains phenomenological. Finally, *M*_*w*_ alone constrains only a few combinations of parameters: in the fits, several of the heated-phase rates are almost perfectly correlated (*r* (*ω, γ* ^(2)^) ≈ 0.97, *r*(*γ* ^(2)^, *k* ^(2)^) = 0.98, *r* (*ω, k* ^(2)^) = 0.93), so that additional observables, such as SEC or AFM size distributions at several time points, would be required to identify the individual rates.

The global sensitivity analysis (Section S10) shows that the parameters with the greatest influence on *M*_*w*_ depend on concentration. At *C*_0_ = 8 *µ*M (model units), the dominant parameters are *β, δ*^(2)^, *τ* ^(2)^, *ρ* and *k* ^(2)^, followed by *λ*: the output is controlled by the reassembly of bases and the exchange of material between aggregates and the monomer and dimer pools. At *C*_0_ = 0.5 *µ*M, the processes acting on transient 6-mers dominate (*k* ^(2)^ and *γ* ^(2)^, followed by *β, µ* and *ω*), and the fate of the system is decided by whether bases survive the 6-mer-mediated depolymerization. SRC and PRCC give identical rankings at each concentration. These indices measure the influence of each parameter within the sampled ranges, not its identifiability: since *M*_*w*_ (*t*) is a bulk observable that does not resolve individual species, they indicate which processes matter most for the observed behavior, but cannot establish that the corresponding rates are determined by the data.

## CONCLUSION

We have analyzed a kinetic model of the depolymerization of H190A OvPrP P1 oligomers, built around two transient species, a dimer and a 6-mer, and compared it with SLS measurements. Catalyzed depolymerization has been proposed before for PrP, with a monomeric species shortening polymers and producing damped oscillations around a unique steady state (20, 21). Here, the catalyst is a transient oligomer generated by the fragmentation of bases, and the scheme supports both bistability and sustained oscillations through a supercritical Hopf bifurcation. To our knowledge, this combination has not been reported in models of prion oligomers.

On the mathematical side, we proved that the model is well posed, with a unique global solution that remains nonnegative and conserves mass, and we derived asymptotic approximations of its equilibria at low and intermediate concentrations, which agree well with numerical computations. Numerically, the model is bistable over an intermediate range of concentrations and undergoes a supercritical Hopf bifurcation at higher concentrations. Beyond this bifurcation, the system converges to a limit cycle along which the time-averaged molecular weight departs from its equilibrium value. For both reasons, the long-term molecular weight cannot be determined from the initial concentration alone.

With all kinetic rates fixed and only three calibration parameters fitted, the model reproduces the rapid initial decrease of the molecular weight, the ordering of long-term levels at concentrations of 2 *µ*M and above, and the undershoot at high concentration, which it overestimates by a factor of two to three. It does not reproduce the rebound above the long-term level observed at low concentrations, nor, for a common initial composition, the non-monotonic ordering of long-term levels below 1 *µ*M; for the composition produced by the experimental protocol, bistability does not account for this ordering either. However, keeping *T* and *W* fixed and modifying *S* slightly, within what we assume to be the variability of the experiment, the model does produce a non-monotonic ordering of long-term levels at low concentrations; whether such a variation in *S* actually occurs remains to be verified experimentally. Refitting and sampling of the rates indicate that the rebound is out of reach of the present scheme. Its concentration-independent timescale of about 20 min points to a missing slow, approximately first-order process, possibly a conformational conversion of the assemblies. Finally, the fast sustained oscillations predicted above the Hopf point have no clear experimental counterpart, since the SLS signal shows only brief, isolated spikes.

The model also yields biological insight. Removing its components one at a time shows that the autocatalytic formation of bases is the sole source of bistability, and that the high-concentration undershoot requires the transient 6-mer, its catalyzed depolymerization of bases, and the change of rates upon heating. Bistability leads to a direct experimental prediction: within the bistable range (at concentrations just below those tested here, according to the fitted concentration scale), isolated P1 and pure monomers incubated at the same concentration should relax to different states, with molecular weights differing by up to about four-fold, a difference readily detectable by SLS. In the model, the aggregated state persists by number rather than by size: once diluted and transferred to 50°C, P1 aggregates undergo a fragmentation burst, bases reassemble from the released monomers and dimers, and the system settles into a population of smaller but more numerous aggregates. If this shift from size to number occurs *in vitro*, it would be consistent with the evidence that small oligomeric assemblies are among the most infectious and neurotoxic prion species (3, 29).

These interpretations rest on biological hypotheses, in particular the existence of the transient dimers and 6-mers, which remain to be tested experimentally, for instance by tracking the size distribution of oligomers by SEC or AFM during depolymerization at concentrations on either side of the bistable range. Such observables would also be required to identify the individual rates, since the molecular weight alone constrains only a few combinations of parameters. Future work will address the temperature dependence of the kinetic rates, and the origin of the change of rates between the oligomerization and depolymerization phases, which temperature alone does not explain. We also plan a continuous formulation of the model, in which the discrete equations for the aggregates *E*_*i*_ are replaced by a partial differential equation describing a continuous size distribution, which we expect to improve interpretability and facilitate further analytical approximations.

## DATA AND CODE AVAILABILITY

All original code has been deposited in Zenodo and is publicly accessible at https://doi.org/10.5281/zenodo.24683208 as of the date of publication. A development version is also available at https://github.com/tloureaux/OvPrP_Depolymerization_Model. The time-resolved static light scattering data used in this study are deposited with the code at the Zenodo DOI above (file SLS Data O1.xlsx), and cover all seven monomer-equivalent concentrations of Figs. 4 and 14. All other data needed to evaluate the conclusions are present in the article and its supplemental material.

## AUTHOR CONTRIBUTIONS

L. P.-M. and S.S. designed the research. H.R. carried out all experiments. T.L. and P.L. performed the analysis. T.L. wrote the article. L. P.-M., S.S. and H.R. provided feedback on the manuscript.

## ACKNOWLEDGMENTS

This work is supported by the Joint DMS/NIGMS Initiative to Support Research at the Interface of the Biological and Mathematical Sciences between the National Science Foundation (NSF) and the National Institutes of Health NIH (R01-GM126548, https://www.nsf.gov/funding/pgm_summ.jsp?pims_id=5300), awarded to S.S. This work was supported by the LABEX MILYON (ANR-10-LABX-0070) of Université de Lyon, within the program “Investissements d’Avenir” (ANR-11-IDEX-0007) operated by the French National Research Agency (ANR), awarded to L. P.-M. and P.L. The funders had no role in study design, data collection and analysis, decision to publish, or preparation of the manuscript.

## SUPPLEMENTAL MATERIAL

### S1 WILD-TYPE OLIGOMER FORMATION

**Figure S1:**
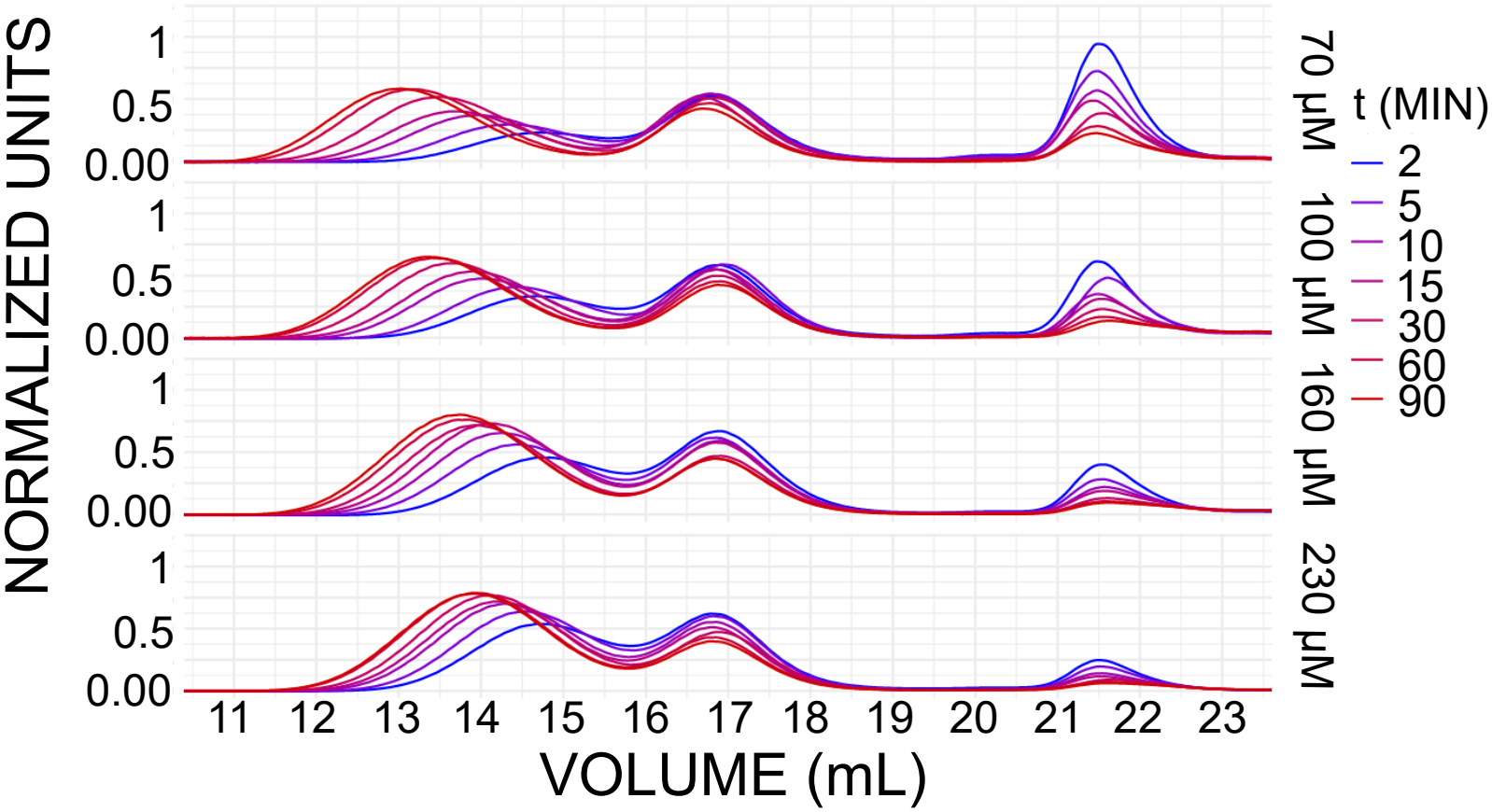
Dynamics of formation of wild-type OvPrP oligomers. Size-exclusion chromatograms taken at various times (indicated by color) during incubation at 48°C and for various initial concentrations of wild-type OvPrP monomers (corresponding to rows).

### S2 PROOFS

#### Proof of Proposition 1

Since all terms in Eq. 1 are polynomial, it is immediate that the vector field defining the system is *C*^1^ on the Banach space 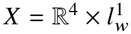, where 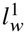 is the weighted sequence space with norm 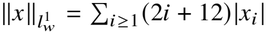; therefore, this vector field is locally Lipschitz continuous. The Cauchy-Lipschitz theorem then gives the existence and uniqueness of a maximal solution. By checking the vector field on the boundary of *X*_+_, it is immediate that *X*_+_ is positively invariant for the system. In particular, *M*^′^ = 2*ωT* + 6*λW*^2^ ≥ 0 whenever *M* = 0. Therefore, assuming the initial condition lies in *X*_+_, all variables stay bounded because of mass conservation, and the maximal solution remains positive over all its definition interval. Therefore, there is no explosion in finite time, which gives the global existence of the solution.

#### Proof of Lemma 2

Assume *W*\* = 0, so that we can rewrite the system (3a-3e) above as follows:

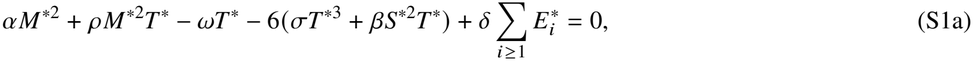

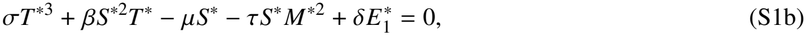

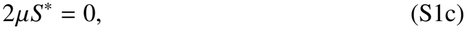

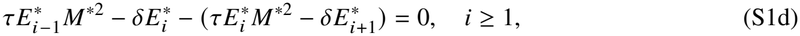

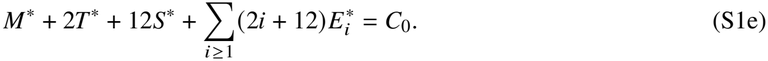

Because all parameters are assumed to be strictly positive, from Eq. S1c we get *S*\* = 0, which turns Eq. S1b into

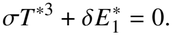

Using Prop. 1, this gives *T* * = 0 and 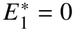 by positivity of the solution. Since we also have 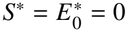, induction using Eq. S1d gives 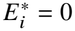 for *i* ≥ 1. This in turns gives *M*\* = 0 from Eq. S1a. Therefore, all components of the equilibrium are zero, but this conflicts with mass conservation in Eq. S1e because *C*_0_ > 0.

#### Proof of Proposition 3

From (3c), we immediately get

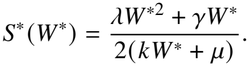

Induction on (3d) gives

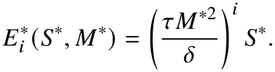

In particular, to ensure boundedness of the solution on its definition interval as enforced by Proposition 1, we need 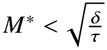.

Using the expression for 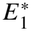, (3b) reduces to

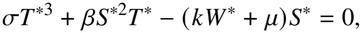

which can be solved for *T* *:

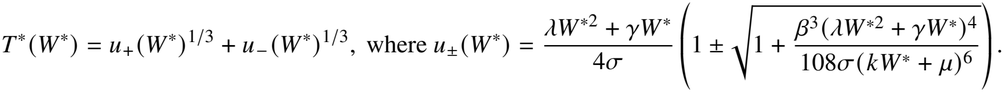

Using

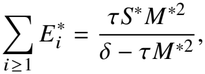

one can rewrite (3a) as

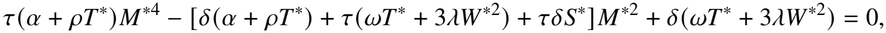

which can be solved for *M*\* and gives 2 positive solutions:

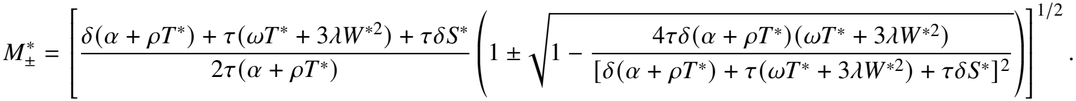

Recall that we need 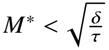. If we define *x* := *δ*(*α* + *ρT* *) and *y* := *τ*(*ωT*\* + 3*λW*^*\**2^), the term inside the square root can be bounded:

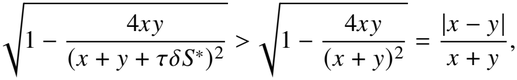

so that

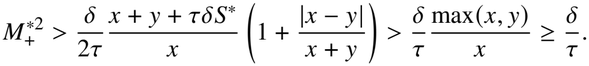

Hence we get

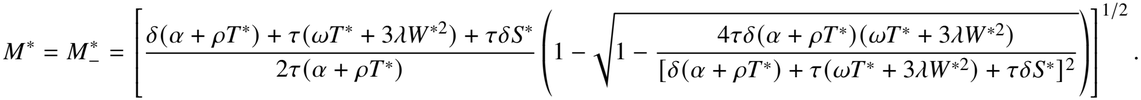

Note that this is a necessary but not sufficient condition to obtain the existence of an equilibrium.

This in turn gives an expression for 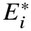 solely in terms of *W*\*. Finally, the mass conservation equation (3e) can be theoretically written as an equation in terms of *W*\*:

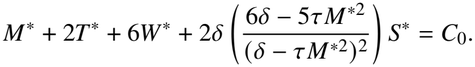

#### Proof of Proposition 4

From the assumptions, we immediately get from Prop. 3:

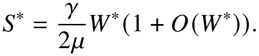

Then,

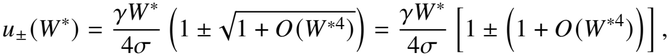

so that

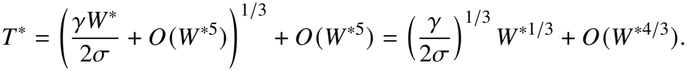

From these asymptotic approximations, we get *ωT*\* >> 3*λW*^*\**2^ and *S*\* = *o*(*T* *), and since *α* + *ρT* * = *α* + *O*(*W*^*\**1/3^) so that

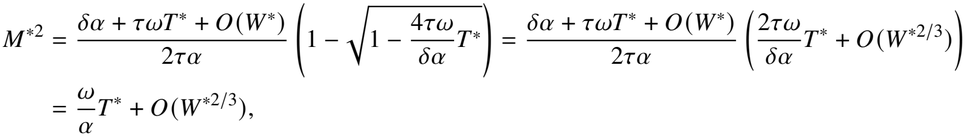

hence

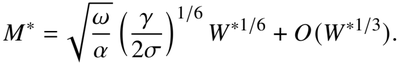

Plugging this expression into 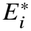 gives

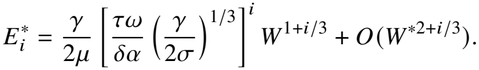

Finally, plugging everything into the conservation equation Eq. 3e to keep the dominant terms, we get

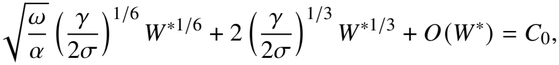

hence

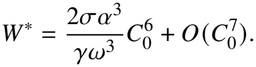

#### Proof of Proposition 5

Since *µ*/*k* = *o*(*W*\*), we get

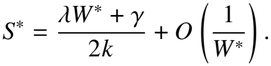

Since *X* (*W*\*) = *ω*(1), one derives

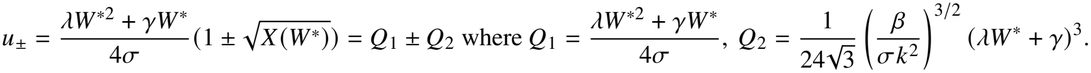

Under the assumption *Q*_1_ = *o*(*Q*_2_), we can write, after defining *ϵ* = *Q*_1_/*Q*_2_:

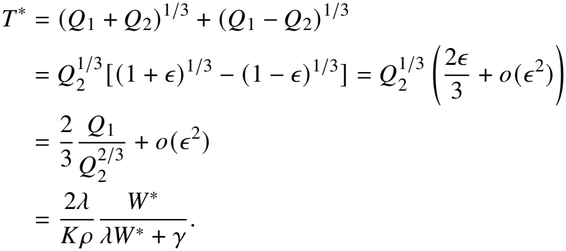

The equation describing *M*\* found in Prop.3 can then be simplified, assuming that 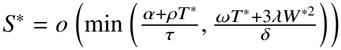, so that we get

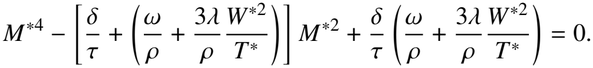

The root 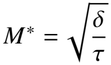 is not acceptable according to Prop.3, leaving one root, which can be written after simplifying:

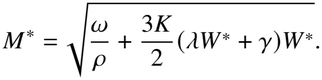

Now, defining 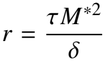 so that 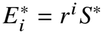, and assuming *r* = *o*(1), one can write

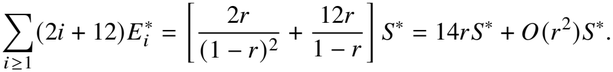

Linearizing all previous equilibrium variables with respect to *W*\* and regrouping in the conservation equation, we get, introducing the variables *A* and *B* defined above:

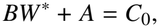

hence the result.

### S3 OLIGOMERIZATION PHASE

**Figure S2:**
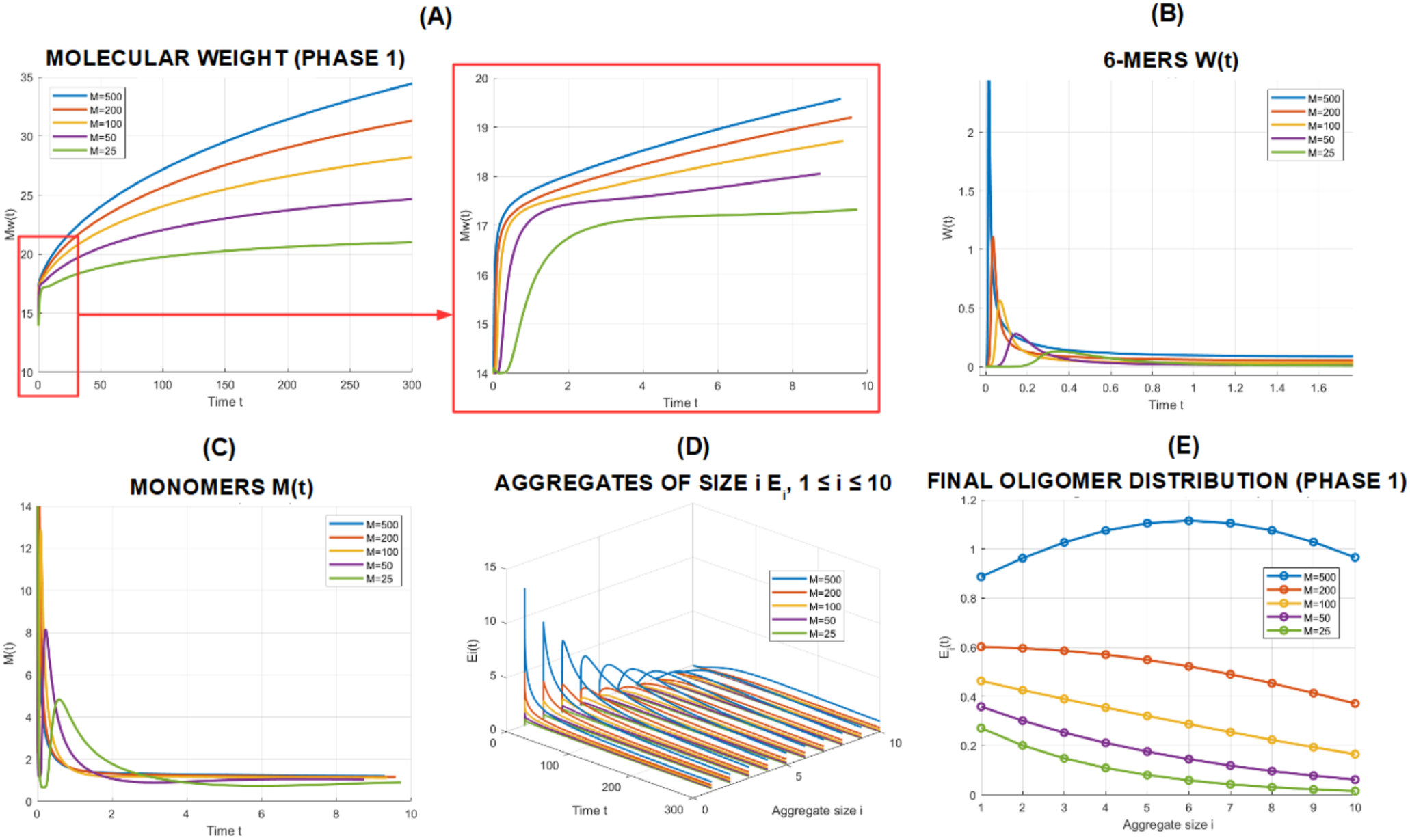
**(A)** Evolution of the average molecular weight during the oligomerization phase for different initial monomer concentrations. Time is in mins. As the initial monomer concentration increases, the average molecular weight grows more rapidly and reaches higher values. The most pronounced increase occurs at early times, when the monomer pool is largest and oligomerization is most active. **(B)** Evolution of the concentrations of transient 6-mers *W* for different initial monomer concentrations. Note the occurrence of a peak at very early times: too many bases *S* are formed initially and disassemble or depolymerize, especially as the influence of *W* gets stronger. Then, the unstable nature of *W* forces it to quickly disassemble into dimers or monomers. **(C)** Evolution of the monomer concentration *M*. Following a rapid initial decrease due to oligomer formation, a fragmentation phase releases monomers back into the system. Eventually, the monomer concentration stabilizes at a low level. **(D)** Evolution of the concentrations of oligomers of size *i, E*_*i*_, for 1 ≤ *i* ≤ 10, during the oligomerization phase for different initial monomer concentrations. Higher initial monomer concentrations lead to the formation of larger amounts of oligomers. Nevertheless, the qualitative dynamics remain unchanged, with the system successively undergoing oligomerization, fragmentation, and stabilization. **(E)** Final distribution of oligomers of sizes 1 to 10 at the end of the oligomerization phase for different initial monomer concentrations. Interestingly, the distribution is not necessarily monotonic with respect to oligomer size. In particular, for an initial monomer concentration of *M* = 500, oligomers of size 6 are the most abundant species.

### S4 OLIGOMERIZATION PHASE

**Figure S3:**
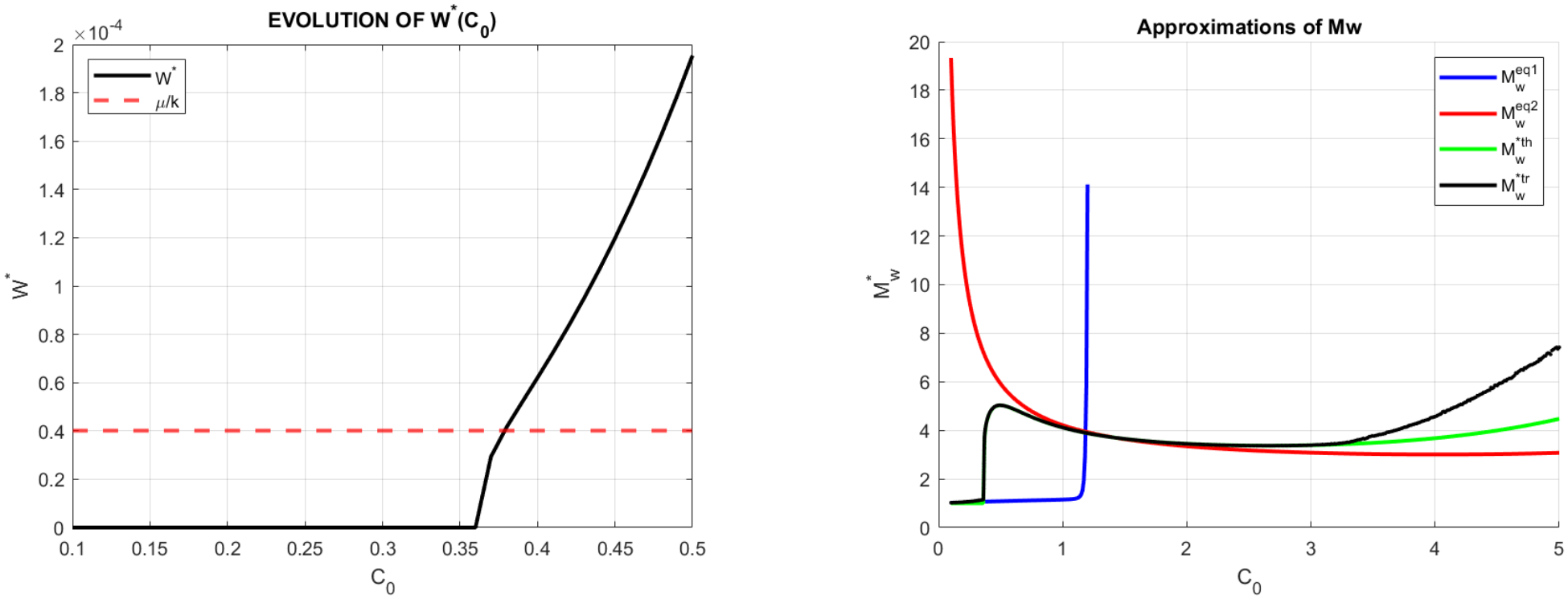
**Left:** Equilibrium concentration of 6-mers *W*\* as a function of *C*_0_, for the parameter values given in Table 2. The dashed line is *µ*/*k*. For 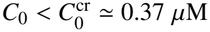, *W*\* = *o*(*µ*/*k*), which is the regime of Proposition 4; at 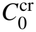, *W*\* jumps above *µ*/*k* and the ordering reverses, *µ*/*k* = *o*(*W*\*), which is the regime of Proposition 5. **Right:** Equilibrium molecular weight given by the asymptotic approximations 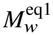 (valid for *W*\* = *o*(*µ*/*k*)) and 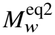 (valid for *µ*/*k* = *o*(*W*\*)), by the exact conservation equation of Proposition 3 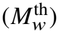, and by simulation (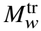, time average over the final 20% of the depolymerization phase). 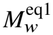 agrees with 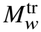 below 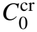, where 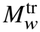 jumps to the upper branch, and diverges near 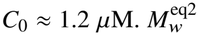 is accurate over an intermediate range, roughly 1 ≲ *C*_0_ ≲ 3 *µ*M. 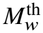 and 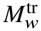 coincide up to the Hopf point 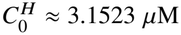, beyond which 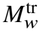 is the average over a limit cycle and lies above the equilibrium value (see Fig. 9).

**Figure S4:**
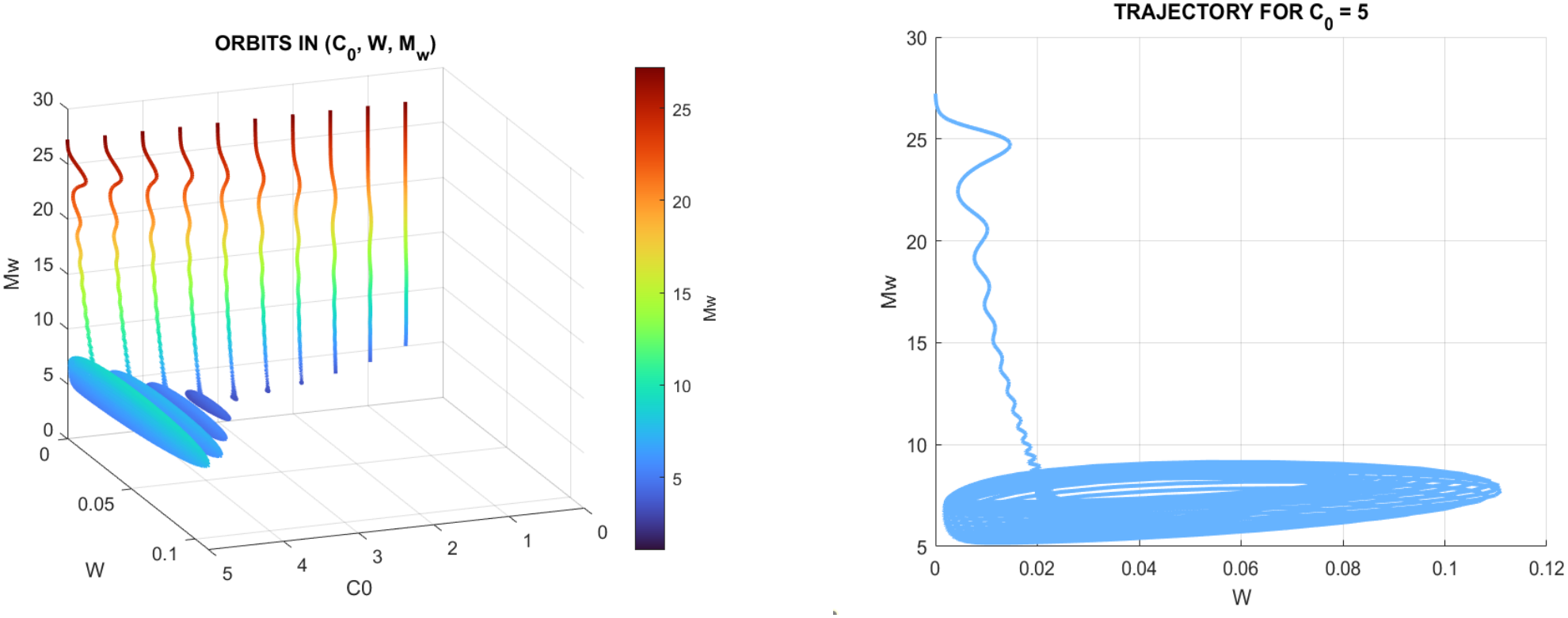
**Left:** Orbits in the (*W, C*_0_, *M*_*w*_) space for several values of *C*_0_. **Right:** Trajectory for *C*_0_ = 5 *µ*M in the (*W, M*_*w*_) plane: after the initial transient, the system settles on a stable limit cycle arising from the supercritical Hopf bifurcation at 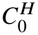, consistent with Figs. 8 and 9.

### S5 BASINS OF ATTRACTION

To test whether the initial abundance of bases selects the long-term branch, we varied the fraction of mass initially present in bases *S* while keeping the rest of the sample in aggregates *E*_*i*_, with the size distribution obtained at the end of the oligomerization phase, and with no free monomers, dimers or 6-mers, as in the experimental protocol. For each total concentration *C*_0_ and initial fraction of bases, the depolymerization phase was simulated for 2000 min with the parameters of Table 2, and the long-term molecular weight was averaged over the last 10% of the run. The boundary between the two basins of attraction is vertical (Fig. S5): for every initial fraction of bases between 0 and 20%, the system reaches the low branch below *C*_0_ ≈ 0.37 *µ*M and the high branch above. Starting from the composition produced by the protocol, the branch is thus determined by *C*_0_ alone; switching to the low branch within the bistable range requires a large fraction of free monomers (Fig. 12).

**Figure S5:**
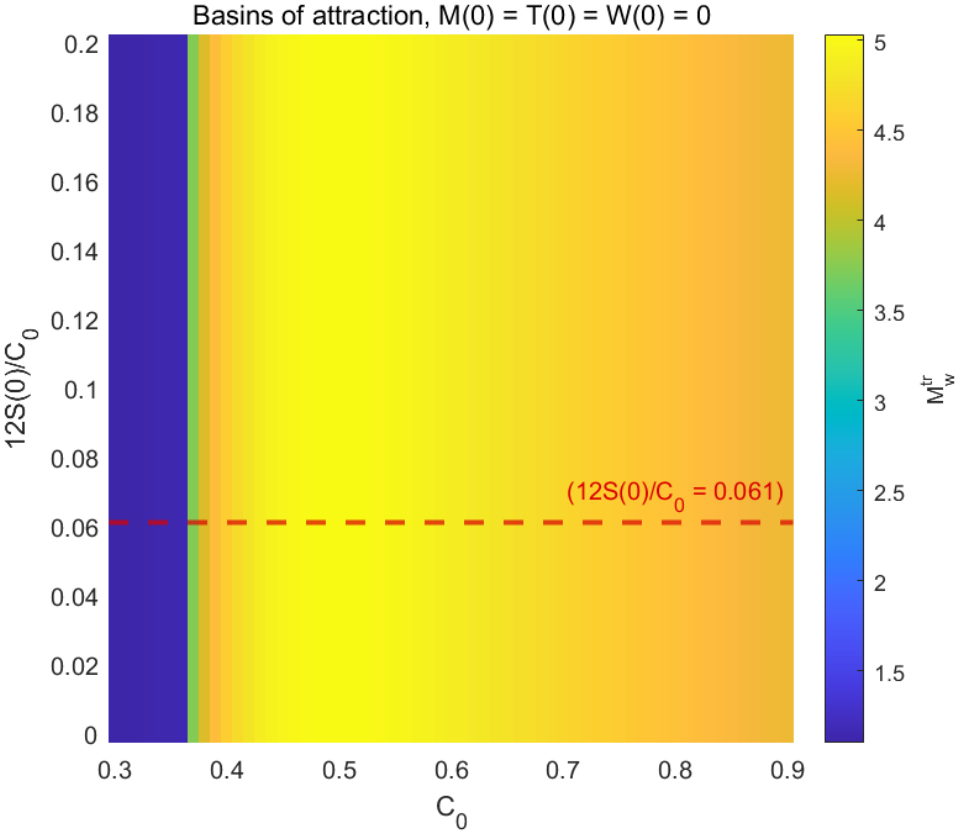
Basins of attraction as a function of the initial fraction of bases. Long-term molecular weight 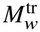 as a function of the total concentration *C*_0_ and of the initial fraction of mass in bases, 12*S* (0)/ *C*_0_, the remainder being aggregates *E*_*i*_ with the size distribution obtained at the end of the oligomerization phase (*M* (0) = *T* (0) = *W* (0) = 0). Dark blue: low branch; yellow: high branch. Red dashed line: composition of the simulated P1 sample; the experiments correspond to this composition at different *C*_0_. Parameters of Table 2.

### S6 DEPOLYMERIZATION AT LOW CONCENTRATION

**Figure S6:**
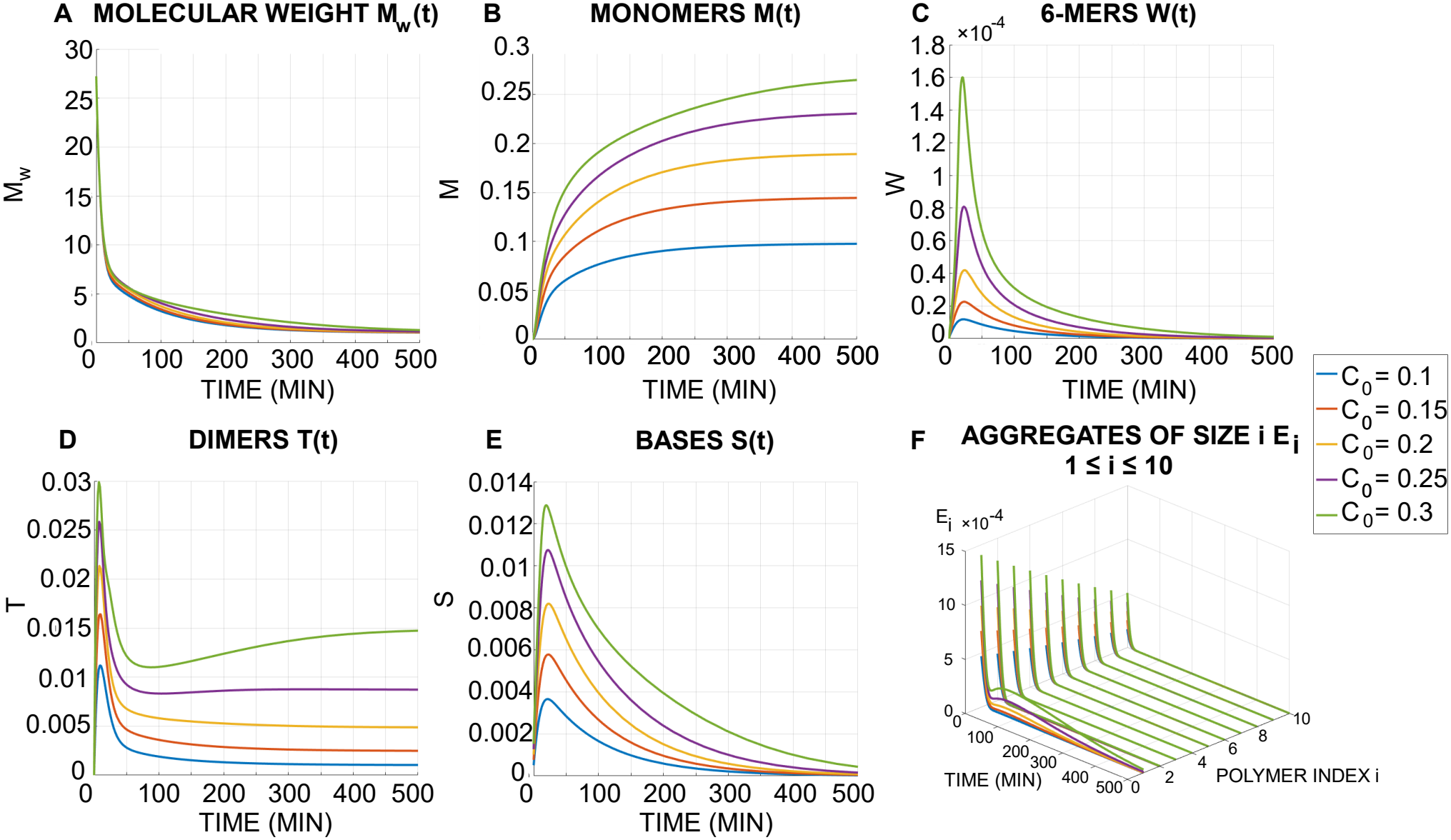
Depolymerization phase at low monomer-equivalent concentrations 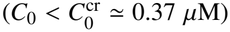. Time is in min. **(A)** Evolution of the average molecular weight. It drops within roughly the first hundred minutes to a low plateau, with little difference between concentrations. **(B)** Evolution of the concentration of monomers *M*. Monomers accumulate steadily and carry most of the mass at the end of the simulation. At such low concentrations, too little material would be available to form complex structures capable of substantially increasing the average size, so that fragmentation would dominate over aggregation. **(C)** Evolution of the concentration of 6-mers *W*. Their concentration peaks sharply at early times, then decreases rapidly. This peak would reflect the fragmentation of the bases and aggregates inherited from the oligomerization phase; since bases are scarce, 6-mers would then be converted into dimers and monomers rather than catalyzing further depolymerization. **(D)** Evolution of the concentration of dimers *T*. Their concentration reaches a plateau, which would be too low to assemble into bases. For *C*_0_ = 0.3 *µ*M, the concentration closest to 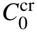, the dimer concentration keeps increasing slowly. This suggests that hysteresis could emerge once dimers become abundant enough to reassemble into bases and thereby seed larger oligomers. **(E)** Evolution of the concentration of bases *S*. The bases inherited from the oligomerization phase decay after an early transient, as too little material would be available to sustain them. **(F)** Evolution of the concentrations of aggregates *E*_*i*_, 1 ≤ *i* ≤ 10. Only trace amounts remain, the shortest aggregates *E*_1_ (14-mers) being the most abundant: the limited amount of material would prevent the formation of longer aggregates.

### S7 FITTING PROCEDURE

The SLS signal was binned in 2-min medians between 2 and 200 min, which is robust to the isolated spikes of the signal; the model was averaged over the same bins, which also averages out the limit-cycle oscillations of period of about 1 min. For each trial value of *s* ∈ [1, 5], the coefficients *c*_1_, *c*_2_ were obtained by weighted linear least squares, each curve being weighted by 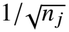, with *n* _*j*_ its number of bins, and *s* was obtained with a bounded golden-section and parabolic search. The weighted RMS residual as a function of *s* is shown in Fig. S7. Transient features were computed on 1-min medians for the data and on the model mapped to SLS units and smoothed over 3 min; the first minimum is the first local minimum after the initial drop with a prominence of at least 30 units. For the refit of the low-concentration curves, *ω, µ, β, γ* ^(2)^ and *k* ^(2)^ were estimated by nonlinear least squares on logarithmic parameters, within a factor 10 of their reference values, from three starting points, with *c*_1_, *c*_2_ obtained by linear least squares at each evaluation. All starts converged to the same solution, with *ω* and *µ* at their lower bounds, and without transient (Table S1).

**Figure S7:**
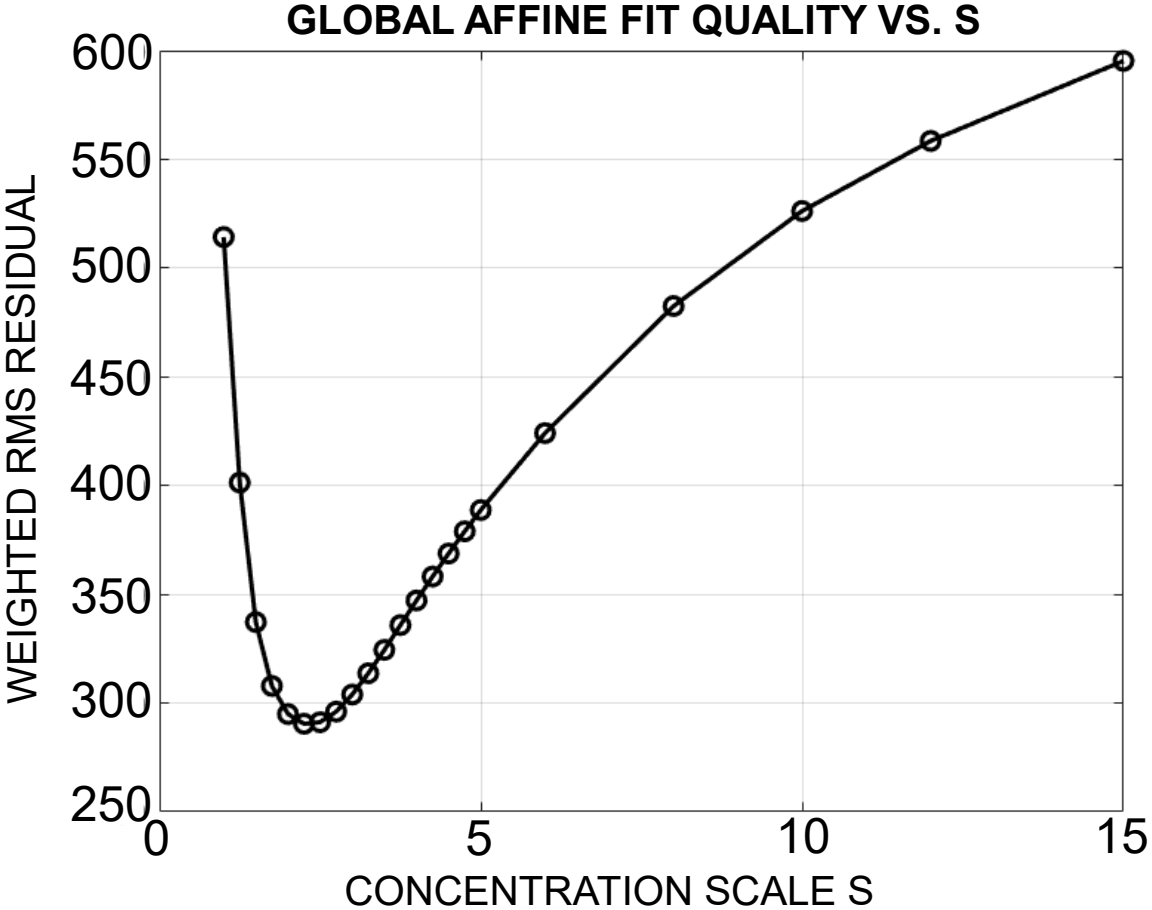
Preliminary fit quality as a function of the concentration scale. Weighted RMS residual of the fit to the SLS data (2-200 min) as a function of *s*, the rates being fixed at the values of Table 2 and *c*_1_, *c*_2_ refitted for each *s*. The minimum lies at *s* ≈ 2.34 (RMS 290 SLS units, against 514 for *s* = 1) and is shallow: the residual stays within 2% of its minimum for 2 ≲ *s* ≲ 2.8.

**Table S1:** Refit of the rates with the largest influence at low concentrations. *ω, µ, β, γ* ^(2)^ and *k* ^(2)^ were estimated on the three lowest concentrations (*C*_0_ = 1, 0.5 and 0.41 *µ*M), with *s* = 2.22 and all other rates held at the values of the preliminary fit, which differ from those of Table 2 for *τ* ^(2)^ = 0.08 and *δ*^(2)^ = 1.44. Starting values: the preliminary fit described in the text (hence *γ* ^(2)^ = 0.8 and *k* ^(2)^ = 25, a decade below the values of Table 2); bounds: factor 10 around the starting values, so *γ* ^(2)^ ∈ [0.08, 8] and *k* ^(2)^ ∈ [2.5, 250]; five times more weight on 2-80 min. All three starting points converged to the same solution.

| Parameter | Start | Fitted | Note |
|---|---|---|---|
| *ω* (min<sup>−1</sup>) | 0.1 | 0.01 | lower bound |
| *μ* (min<sup>−1</sup>) | 0.01 | 0.001 | lower bound |
| *β* (*μ*M<sup>−2</sup> min<sup>−1</sup>) | 150 | 81.8 |  |
| *γ*<sup>(2)</sup> (min<sup>−1</sup>) | 0.8 | 2.00 |  |
| *k*<sup>(2)</sup> (*μ*M<sup>−1</sup> min<sup>−1</sup>) | 25 | 43.6 |  |
| Weighted misfit: 3.30 × 10<sup>5</sup> → 3.06 × 10<sup>5</sup> (−7%) |  |  |  |
| Rise above the long-term level at 0.5 *μ*M: data 690, model 0 (SLS units) |  |  |  |
| Correlations: *r*(*ω*, *γ*<sup>(2)</sup>) = 0.97, *r*(*γ*<sup>(2)</sup>, *k*<sup>(2)</sup>) = 0.98, *r*(*ω*, *k*<sup>(2)</sup>) = 0.93 |  |  |  |

### S8 GLOBAL SAMPLING

To test whether the rise above the long-term level observed at low concentrations is accessible to the model, 10^4^ parameter sets were drawn by Latin hypercube sampling. Each of the 15 rates was log-uniformly distributed within a factor of ten either side of its reference value (Table 2), reflecting an order-of-magnitude uncertainty, and the concentration scale *s* within [1, 5]. The phase-1 and phase-2 rates were drawn independently, with no constraint tying one to the other. For each set, the oligomerization and depolymerization phases were simulated as in the main text, the latter at *C*_0_ = 0.5 *µ*M for 200 min, and the molecular weight was smoothed over 3 min. The transient was then described by the depth of its minimum below the long-term level (mean over 150-200 min), the subsequent rise above this level, and the times of the minimum and maximum, the depth and rise being expressed relative to the initial drop of the signal so that they can be compared with the data without the affine map of Eq. 2. In addition, each phase-2 rate was constrained to lie between one and twenty-five times its phase-1 value, so that heating can only accelerate *γ, τ, δ* and *k*; this constraint narrows the region actually explored and should be kept in mind when reading the conclusions drawn below. Sets whose molecular weight still varied by more than 2% of the initial drop over 150-200 min were classified as sustained oscillations. The others were classified as monotone, dip only, rise only, or dip followed by a rise, the latter requiring a dip and a rise of at least 2% of the initial drop, a minimum between 10 and 30 min, and a maximum before 120 min, as in the data.

Of the 9988 valid simulations, 7439 were monotone, 579 showed a dip only, 11 a rise only, and 1949 sustained oscillations. Only 10 sets (0.1%) produced a dip followed by a rise (Fig. S8). The closest of them reproduce the time of the minimum, but their rise reaches at most half the observed amplitude and peaks earlier than in the data (Fig. S8B), and none of them reproduces the undershoot observed at 8 *µ*M. More generally, the sampled transients trade undershoot against overshoot: sets whose minimum occurs near the observed time show almost no subsequent rise, whereas the few sets with a substantial rise reach their minimum earlier than observed (Fig. S8A). These results hold within the sampled window and do not exclude parameter regions outside it. A second screen of the same size, in which each phase-2 rate was instead drawn between one and twenty-five times its phase-1 value, so that heating can only accelerate *γ, τ, δ* and *k*, produced no dip followed by a rise at all (none out of 9996 valid simulations). The unconstrained screen reported above therefore gives the model its best chance of reproducing the transient.

**Figure S8:**
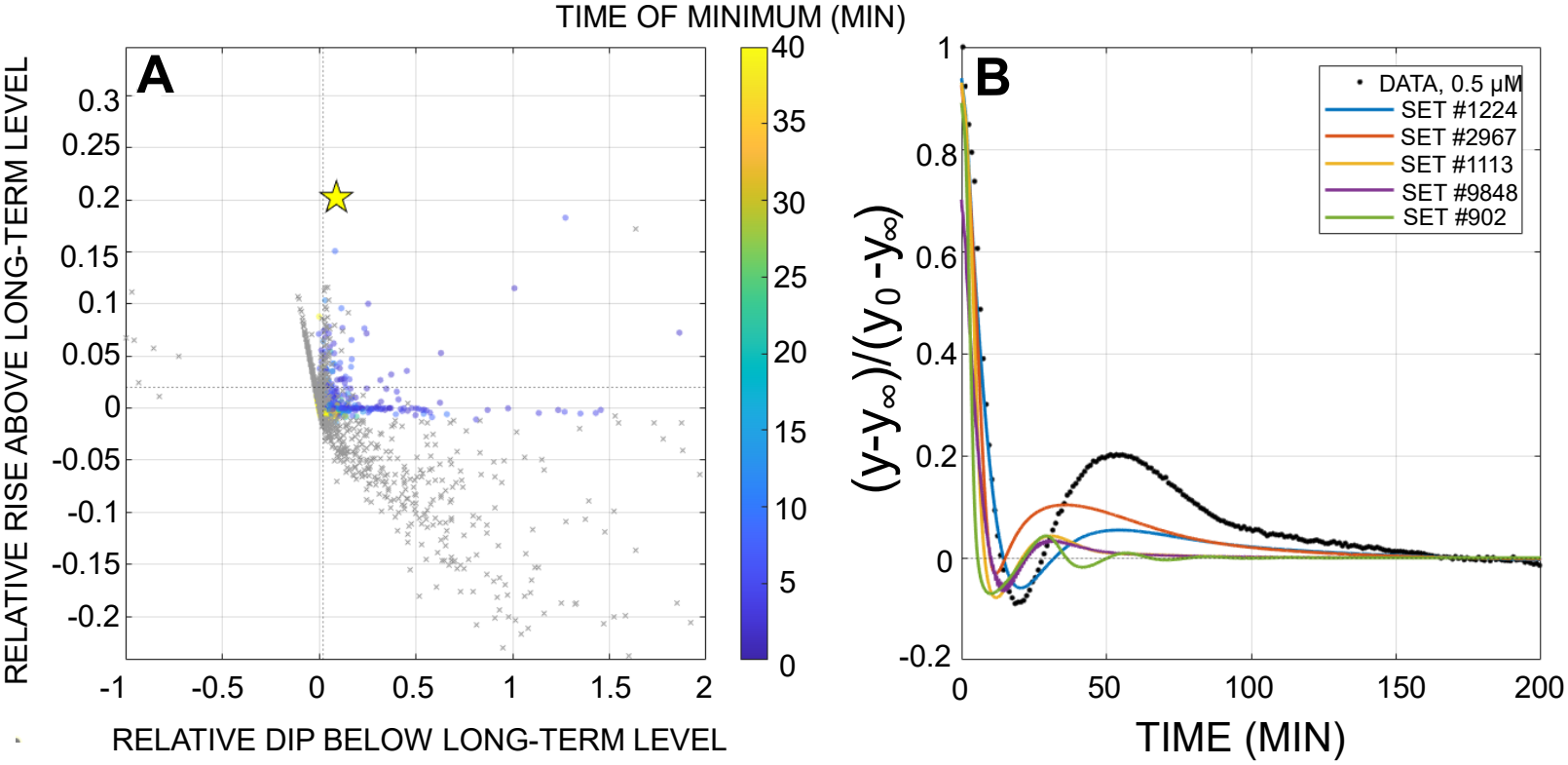
Global sampling of the parameter space. **(A)** Shape of the simulated transient at *C*_0_ = 0.5 *µ*M for 10^4^ parameter sets drawn by Latin hypercube sampling (Section S8): depth of the first minimum below the long-term level against the subsequent rise above it, both relative to the initial drop of the signal. Colors: time of the minimum (minima later than 40 min in yellow). Grey crosses: sets with sustained oscillations. Star: data. Dotted lines: thresholds used to classify a dip and a rise. Sets whose minimum occurs near the observed time show almost no rise, whereas the few sets reaching rises of 0.1-0.18 (the data star is at 0.20) have their minimum earlier than observed and are therefore not counted as hits, whose rise reaches at most 0.10. **(B)** Normalized signal (*y* − *y*_∞_) /(*y*_0_ − *y* _∞_) at 0.5 *µ*M, where *y*_0_ is the initial value and *y*_∞_ the long-term level: data (dots) and the five sampled parameter sets closest to the data (lines). The minimum is reproduced at about the observed time, but the subsequent rise reaches at most half the observed amplitude (0.10 against 0.20) and peaks earlier.

### S9 ABLATION OF MODEL COMPONENTS

To identify which components of the kinetic scheme produce each behavior, we removed them one at a time while keeping all other rates at the values of Table 2: the catalyzed depolymerization of *S* by *W* (*k* = 0), the self-disintegration of *W* into monomers (*λ* = 0), the autocatalysis of *S* (*β* = 0, spontaneous formation *σ* kept) and of *T* (*ρ* = 0, *α* kept), in both phases. Two structural variants were also considered: the release of two monomers instead of a dimer upon depolymerization of *E*_*i* + 1_, and the removal of the 6-mer *W*, bases then disassembling directly into six dimers at rate *µ*. Finally, the same rates were used in both phases (phase-1 values). For each variant, we checked (i) bistability, by comparing the long-term *M*_*w*_ reached from isolated P1 and from pure monomers after 3000 min (relative difference above 20%), and (ii) sustained oscillations, as a relative peak-to-peak variation of *M*_*w*_ above 1% over the last 20% of the run, both on 13 concentrations between 0.1 and 10 *µ*M (model units); and (iii) the fit to the SLS data, refitting *s, c*_1_ and *c*_2_ as in Section S7. Results are summarized in Table S2 and Fig. S9.

**Table S2:**
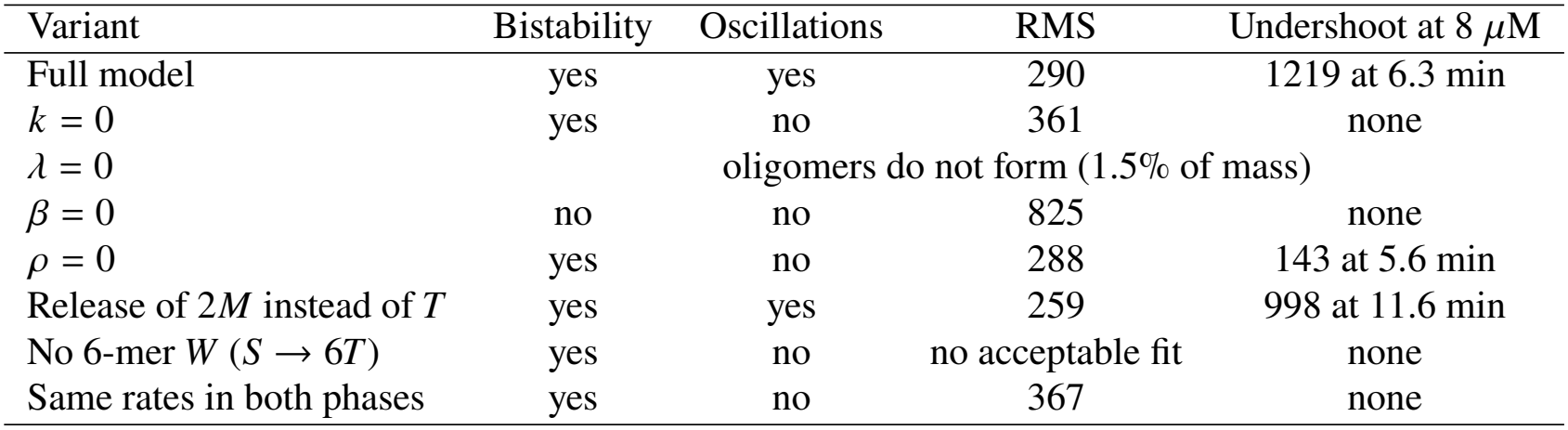
Ablation of model components. Each component is removed in turn, the remaining rates being fixed at the values of Table 2; the concentration scale *s* and the coefficients *c*_1_, *c*_2_ are refitted. Bistability and sustained oscillations are assessed on 13 concentrations between 0.1 and 10 *µ*M (model units). RMS: weighted root-mean-square residual of the fit to the SLS data (SLS units). Undershoot: depth and time of the first minimum at 8 *µ*M at the fitted *s* (data: 435 units at 15.5 min). No variant produces the rise above the long-term level observed at 0.5 *µ*M.

| Variant | Bistability | Oscillations | RMS | Undershoot at 8 *µ*M |
|---|---|---|---|---|
| Full model | yes | yes | 290 | 1219 at 6.3 min |
| *k* = 0 | yes | no | 361 | none |
| *λ* = 0 | oligomers do not form (1.5% of mass) |  |  |  |
| *β* = 0 | no | no | 825 | none |
| *ρ* = 0 | yes | no | 288 | 143 at 5.6 min |
| Release of 2*M* instead of *T* | yes | yes | 259 | 998 at 11.6 min |
| No 6-mer *W* (*S* → 6*T*) | yes | no | no acceptable fit | none |
| Same rates in both phases | yes | no | 367 | none |

**Figure S9:**
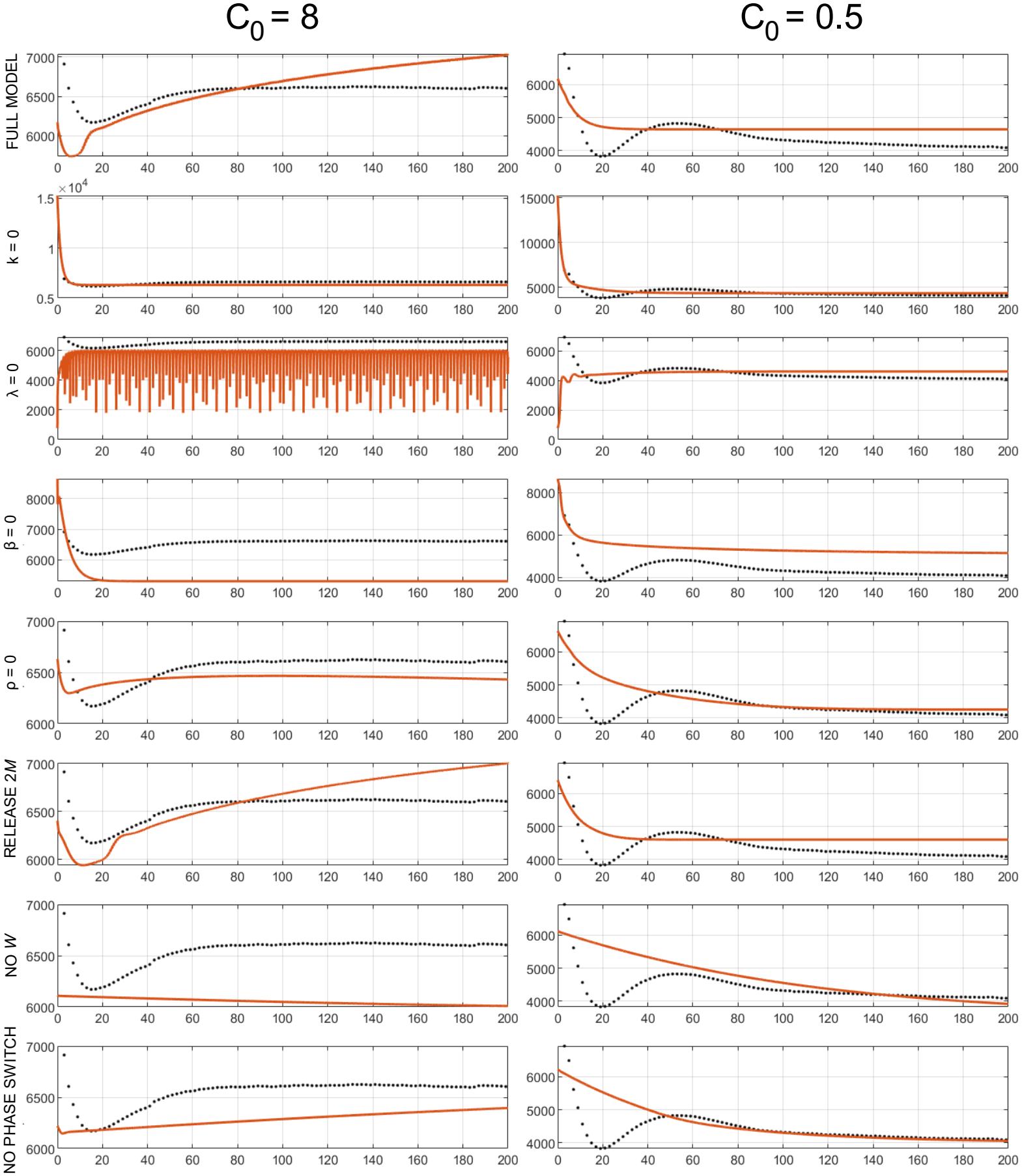
Ablated models compared with the SLS data at *C*_0_ = 8 *µ*M (left) and *C*_0_ = 0.5 *µ*M (right). Each row corresponds to one variant of Table S2, which uses the parameters of Table 2 except for the removed component. Dots: SLS data (medians over 2-min bins); lines: model. For each variant, the concentration scale *s* and the coefficients *c*_1_, *c*_2_ were refitted on the seven concentrations, using data between 2 and 200 min.

### S10 GLOBAL SENSITIVITY ANALYSIS

To assess which kinetic processes most strongly shape the predicted molecular weight, we performed a global sensitivity analysis of the full two-phase numerical scheme of Fig. 7, using the same solver as for the simulations (phase 1 from *M*_0_ = 100 *µ*M over 0 ≤ *t* ≤ 300, followed by phase 2 over 0 ≤ *t* ≤ 500). 15 parameters were varied simultaneously: the seven rates shared by both phases (*α, ρ, ω, σ, β, µ, λ*), and the phase-specific values of *γ, τ, δ* and *k*, written with superscripts ^(1)^ for the oligomerization phase and ^(2)^ for the depolymerization phase (Table 2). The indices of the shared parameters therefore combine their influence on both phases, whereas the phase-specific parameters separate the effect of the oligomerization kinetics, which set the initial distribution of aggregates, from that of the depolymerization kinetics.

We drew *N* = 300 parameter sets by Latin hypercube sampling, each parameter being uniformly distributed between half and twice its default value. For each parameter set, the output was the molecular weight at the end of the depolymerization phase, *M*_*w*_ (*t* = 500). In the pooled analysis, this output was averaged over the seven concentrations *C*_0_ ∈ {8, 6, 4, 2, 1, 0.5, 0.41} *µ*M used in the experiments of Fig. 4. Separate analyses were performed at a high (*C*_0_ = 8 *µ*M) and a low (*C*_0_ = 0.5 *µ*M) concentration, with the output taken at that single concentration.

Two complementary indices were computed. Standardized regression coefficients (SRC) are the coefficients of a linear regression of the output on the inputs, after both are standardized to zero mean and unit variance. Partial rank correlation coefficients (PRCC) are computed on rank-transformed data and measure the monotonic association between each parameter and the output after removing the linear effect of all other parameters; they remain reliable for nonlinear but monotonic relationships. Table S3 reports the absolute values of both indices.

**Table S3:** Global sensitivity indices of the final molecular weight *M*_*w*_ (*t* = 500) with respect to the model parameters (absolute values). Superscripts ^(1)^ and ^(2)^ denote the oligomerization and depolymerization values of the phase-specific parameters; other parameters are shared by both phases. Parameters are ordered by decreasing pooled PRCC. Bold entries mark the dominant parameters in each column.

|  | All *C*<sub>0</sub> (pooled) |  | *C*<sub>0</sub> = 8 *µ*M |  | *C*<sub>0</sub> = 0.5 *µ*M |  |
| Parameter | SRC | PRCC | SRC | PRCC | SRC | PRCC |
|---|---|---|---|---|---|---|
| *β* | 0.5264 | **0.8028** | 0.5631 | **0.7148** | 0.2226 | **0.5455** |
| *k*<sup>(2)</sup> | 0.5290 | **0.8007** | 0.1920 | **0.3315** | 0.6597 | **0.8892** |
| *δ*<sup>(2)</sup> | 0.3212 | **0.6347** | 0.3384 | **0.5277** | 0.0330 | 0.0969 |
| *γ*<sup>(2)</sup> | 0.2961 | **0.6015** | 0.0716 | 0.1302 | 0.6087 | **0.8731** |
| *τ*<sup>(2)</sup> | 0.2558 | **0.5428** | 0.2914 | **0.4688** | 0.0756 | 0.2180 |
| *ρ* | 0.1640 | 0.3867 | 0.2352 | **0.3960** | 0.1087 | 0.3042 |
| *µ* | 0.1047 | 0.2605 | 0.0614 | 0.1114 | 0.2211 | **0.5415** |
| *λ* | 0.0384 | 0.0963 | 0.1325 | 0.2339 | 0.0021 | 0.0061 |
| *k*<sup>(1)</sup> | 0.0283 | 0.0724 | 0.0299 | 0.0548 | 0.0297 | 0.0878 |
| *α* | 0.0225 | 0.0575 | 0.0199 | 0.0362 | 0.0597 | 0.1743 |
| *σ* | 0.0210 | 0.0537 | 0.0209 | 0.0381 | 0.0093 | 0.0273 |
| *ω* | 0.0175 | 0.0446 | 0.0085 | 0.0156 | 0.1945 | **0.4930** |
| *τ*<sup>(1)</sup> | 0.0122 | 0.0313 | 0.0213 | 0.0392 | 0.0015 | 0.0043 |
| *γ*<sup>(1)</sup> | 0.0053 | 0.0133 | 0.0505 | 0.0920 | 0.0152 | 0.0446 |
| *δ*<sup>(1)</sup> | 0.0040 | 0.0104 | 0.0150 | 0.0272 | 0.0266 | 0.0785 |

#### Pooled analysis

Over the full range of concentrations, the molecular weight is driven mainly by the autocatalytic formation of bases (*β*) and their catalyzed depolymerization by 6-mers during heating (*k* ^(2)^), whose PRCC values are nearly equal (≈ 0.80). They are followed by the depolymerization-phase rates of aggregate fragmentation (*δ*^(2)^), 6-mer disassembly (*γ* ^(2)^) and aggregate growth (*τ* ^(2)^), with PRCC between 0.54 and 0.63. The autocatalysis of dimers (*ρ*) and the disassembly of bases (*µ*) have a moderate influence, while *λ, α, σ* and *ω* have PRCC below 0.1. The small influence of *α* and *σ* is consistent with their role as slow spontaneous nucleation rates, which are dominated by the autocatalytic pathways *ρ* and *β* once structured species are present.

All four oligomerization-specific parameters (*γ* ^(1)^, *τ* ^(1)^, *δ*^(1)^, *k* ^(1)^) have PRCC below 0.1, whereas their depolymerization counterparts are among the most influential parameters. Within the sampled ranges, the predicted *M*_*w*_ is therefore controlled by the kinetics of the heated phase rather than by the details of how the initial P1 population was formed. This does not contradict the sensitivity to the initial composition near the hysteresis (Fig. 11): varying the oligomerization rates by at most a factor of two changes the initial distribution only moderately, and the pooled output averages over concentrations that lie mostly outside the bistable range.

#### Concentration dependence

The ranking changes markedly with *C*_0_. At high concentration (*C*_0_ = 8 *µ*M), the dominant parameters are *β, δ*^(2)^, *τ* ^(2)^, *ρ* and *k* ^(2)^, followed by *λ*: the output is controlled by the reassembly of bases and by the exchange of material between aggregates and the monomer and dimer pools, in line with the sustained aggregation-fragmentation cycles described in Fig. 13. At low concentration (*C*_0_ = 0.5 *µ*M), the processes acting on transient 6-mers dominate: *k* ^(2)^ and *γ* ^(2)^ reach PRCC values of 0.89 and 0.87, followed by *β, µ* and *ω*, while the aggregate growth and fragmentation rates *δ*^(2)^ and *τ* ^(2)^ become minor and *λ* is negligible. In this regime the fate of the system is decided by whether bases survive the 6-mer-mediated depolymerization, consistent with the fragmentation-dominated dynamics of Fig. S6.

**Figure 13:**
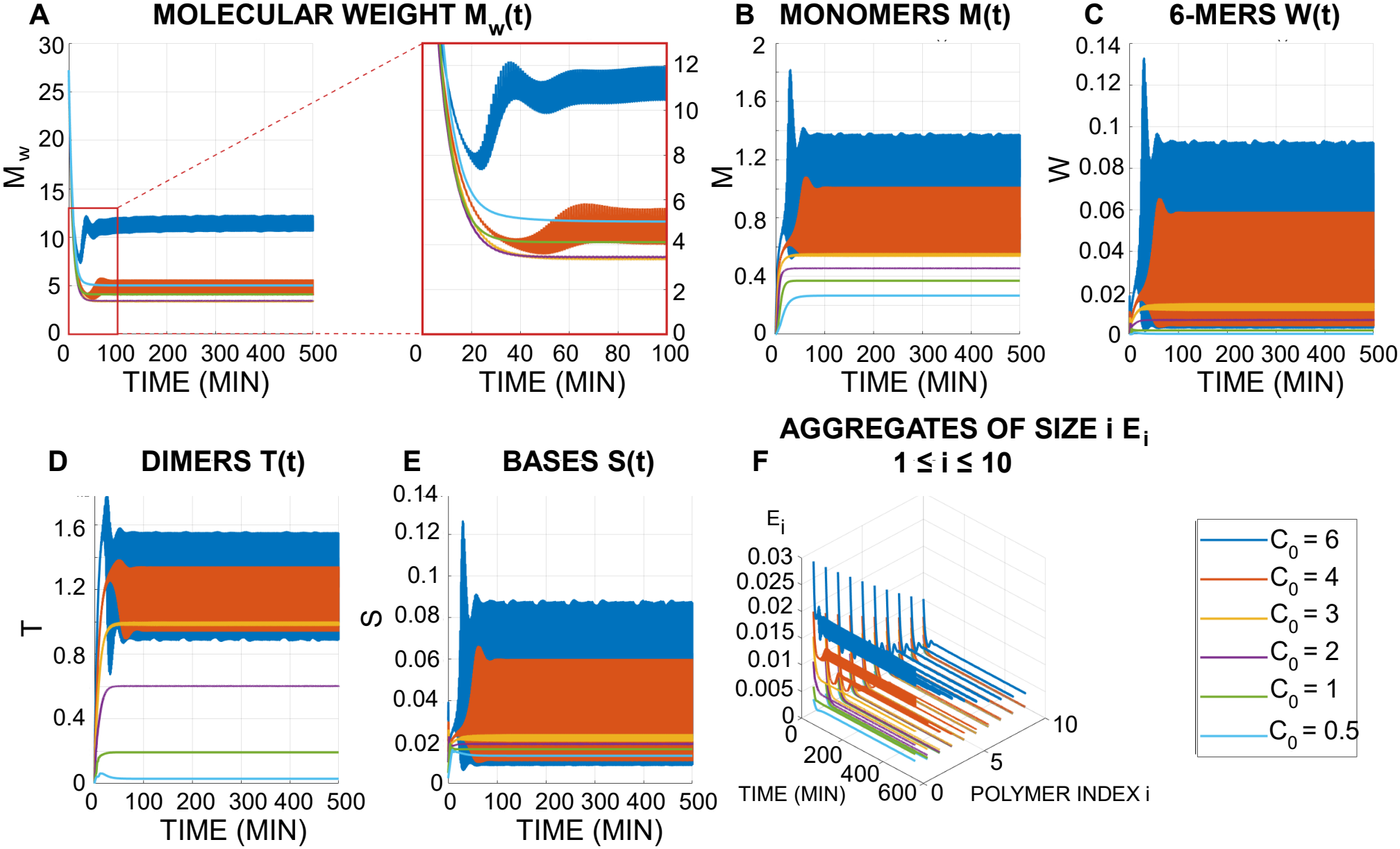
Depolymerization phase at intermediate and high monomer-equivalent concentrations *C*_0_, with the parameters of Table 2. Time is in min. **(A)** Evolution of the average molecular weight, with the first 100 min enlarged. Two timescales are visible: a long one, with an initial drop followed, at the highest concentrations, by a partial recovery (undershoot), and a short one, with tightly spaced oscillations that could correspond to the fast fluctuations of the experimental SLS signal. The initial drop would occur because the aggregates inherited from the oligomerization phase are too large for the system to sustain, so that fragmentation drives the average size down. Once the monomer pool is large enough, bases could reassemble and act as seeds for new aggregates, and the alternation of aggregation and fragmentation would make the average size oscillate. Below the Hopf point 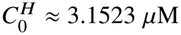, these oscillations are damped and the system converges to its equilibrium; above it (*C*_0_ = 4 and 6 *µ*M), they persist on a stable limit cycle. **(B)** Evolution of the concentration of monomers *M*. The monomer pool increases at early times, then rises sharply at the minimum of the undershoot in (A), when the concentration of 6-mers peaks. This rise would result from a large fragmentation phase: part of the 6-mers would disintegrate directly into monomers, while another part would break down into dimers *T*, themselves partly dissociating into monomers. **(C)** Evolution of the concentration of 6-mers *W*. Their concentration peaks at early times, which would reflect the fragmentation of large aggregates *E*_*i*_, then decreases as they are converted into dimers and monomers. The concentration of 6-mers remains low compared with that of monomers and dimers throughout. **(D)** Evolution of the concentration of dimers *T*. Their concentration peaks at early times, presumably because of fragmentation, then decreases as aggregates *E*_*i*_ grow by incorporating them. **(E)** Evolution of the concentration of bases *S*. At higher *C*_0_, the number of bases increases sharply after the fragmentation burst, as the released monomers and dimers would be sufficient to reassemble into new bases. **(F)** Evolution of the concentrations of aggregates *E*_*i*_, 1 ≤ *i* ≤ 10. All sizes first decrease during the initial fragmentation burst, then increase again, which could result from two combined effects: the growing number of bases *S*, acting as seeds for new aggregates, and the large pool of monomers available to form dimers *T*. The initially broad size distribution thus gives way to shorter but more numerous aggregates, which would amount to a shift from a strategy based on size to one based on number. In (B)-(E), the thick bands for *C*_0_ = 4 and 6 *µ*M are the sustained oscillations of the limit cycle.

**Figure 14:**
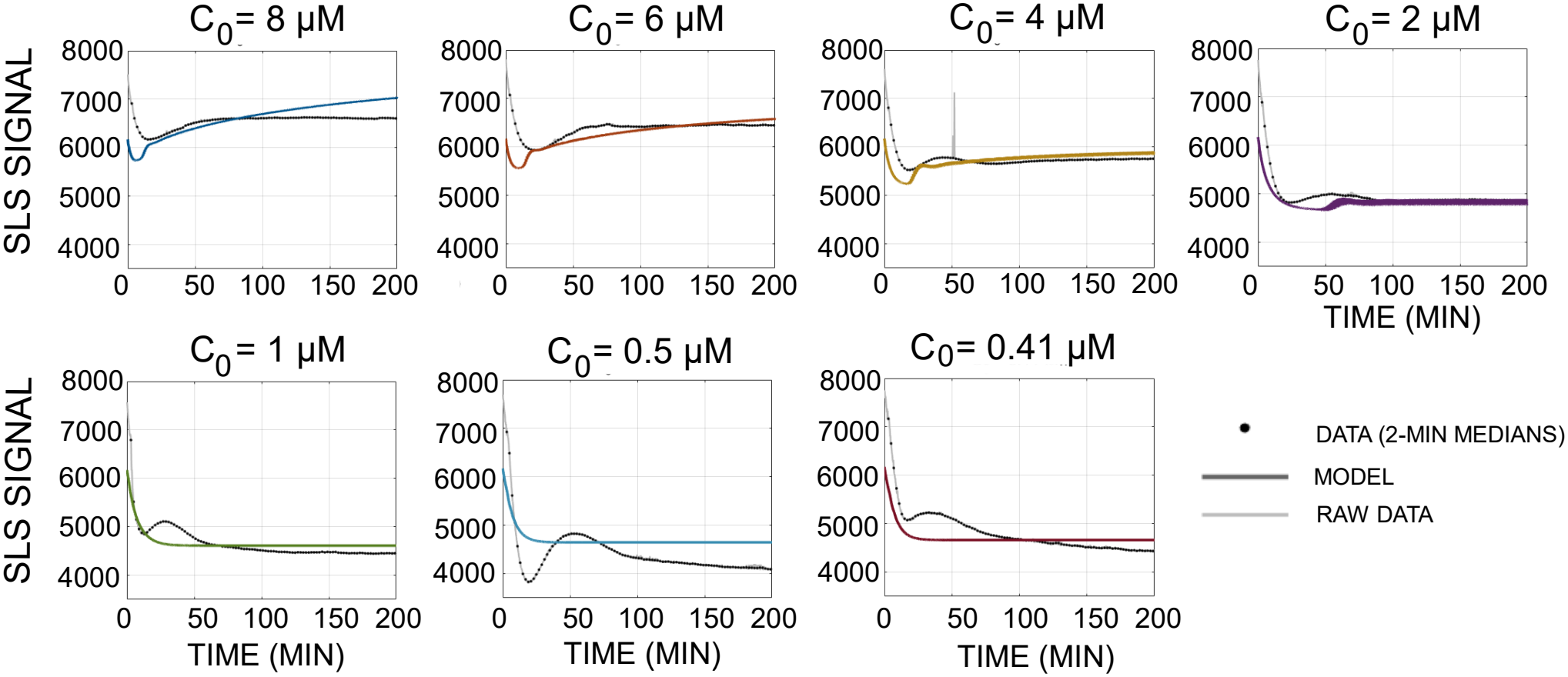
Comparison of the model with the SLS data. Depolymerization signal at seven monomer-equivalent concentrations: raw data (pale), medians over 2-min bins (dots) and model (solid line). The model uses the parameters of Table 2 with the fitted concentration scale *s* = 2.34 and is mapped to SLS units by *SLS* = *c*_1_*M*_*w*_ + *c*_2_, with *c*_1_ = 65.5 and *c*_2_ = 4389 shared by all concentrations. Only data between 2 and 200 min were used for the fit.

#### Consistency of the two indices

At each fixed concentration, SRC and PRCC give identical parameter rankings; in the pooled analysis, they differ only by the order of *β* and *k* ^(2)^, whose indices are nearly equal. PRCC values are systematically larger than SRC values, as expected when the output depends nonlinearly but monotonically on the parameters. As discussed in the main text, these indices quantify the influence of each parameter on *M*_*w*_ within the sampled ranges and do not establish practical identifiability.

